# Subspecies structure guides genomic prediction and cross choice in an African groundnut breeding collection

**DOI:** 10.64898/2026.12.21.775841

**Authors:** Benjamin Aboagye Danso, Benjamin Narh-Madey, Pearl Abu, Mavis Osei-Wusu, Theresa Ankamah-Yeboah, Wilson Kyere, Charles Nelimor, Richard Oteng-Frimpong

## Abstract

The Groundnut Improvement Network for Africa (GINA) pools germplasm across two subspecies of *Arachis hypogaea*. We asked how much accuracy genomic prediction loses between subspecies, whether it is stable between seasons, and what the difference means for cross choice. We genotyped 1,049 accessions at 8,429 markers and phenotyped 284 core lines over two Ghanaian seasons. Within a subspecies, predictive ability spanned -0.12 to 0.49 across 13 traits and 0.32–0.45 for seed and pod weight. Between subspecies, 42% predictive ability was retained against 69–71% under identical effects. Subspecies and trial were confounded, leaving part of that loss to trial interaction. Pod length, pod width and seed length maintained their ranking between seasons (genetic correlation 0.62–0.83) while plant height did not (0.00–0.05). Modelling genotype by season interaction changed predictive ability by at most 0.011, while a line’s earlier record raised it to 0.43 from 0.30. Seed weight was highly heritable within a trial (broad-sense heritability 0.98). Multi-locus scans identified 23 significant markers among which the most significant was AX-176812054 on chromosome A04 for rust (*p* = 1.2 × 10^-16^). For equal seed-weight gain per year, one field cycle must span 2.7–3.1 genomic cycles. Between-cluster crosses have 2.5–2.7 times the progeny variance of within-cluster crosses. Overall, genomic prediction supports selection on pod and seed traits within a subspecies and between seasons.

## 1. Introduction

Groundnut (*Arachis hypogaea* L.) is a major food and cash crop for smallholder farmers in sub-Saharan Africa, yet the programmes that breed it are small. Most researchers work with limited budgets, one or two trial sites and a few hundred lines per year. For programmes of this size, field selection is slow and costly. A line has to be grown, replicated and scored over several seasons before breeders can assess and analyze it, as such, every season spent testing delays the next round of crosses (Heffner et al. 2010). To accelerate breeding, these programmes need a cheaper way to rank lines early. Genomic selection is one such alternative. It predicts the breeding value of a line from its marker genotype, allowing parents to be chosen before the field data are complete. A single genotyping run can replace part of the field testing, which can shorten the breeding cycle and lower its cost (Meuwissen et al. 2001; Hickey et al. 2017). In groundnut, genomic prediction has been accurate within single breeding populations and across multi-environment trials (Pandey et al. 2020; Lubanga et al. 2025).

That accuracy requires a large training population of lines that are both genotyped and phenotyped, larger than most African groundnut programmes maintain on their own. However, pooling germplasm across programmes is one way to reach the required size. The Groundnut Improvement Network for Africa has pioneered this step. It assembled 1,049 breeding lines, varieties and landraces from ten programmes in nine countries and genotyped them on the Axiom_Arachis2 array (Condé et al. 2023).

Pooling, however, brings together material that differs genetically. The GINA collection divides mainly by subspecies, into *fastigiata* (Spanish and Valencia market types) and *hypogaea* (Virginia types), and the Senegalese Precol lines, derived from interspecific crosses with wild *Arachis* species, form a separate group (Condé et al. 2023). This division has a significant effect on genomic prediction. A marker effect estimated in one group transfers to another only if the two groups share the allele frequencies at causal loci and the linkage disequilibrium (LD) between markers and those loci. Where they differ, accuracy declines, and in cattle and cereals it falls further as the genetic distance between training and target populations grows (de Roos et al. 2008; Lorenz and Smith 2015; Wientjes et al. 2015; Scutari et al. 2016). A pooled African training set could therefore strengthen a programme’s genomic predictions, or it could dilute the information most relevant to that programme’s own subspecies. For the two groundnut subspecies, the size of the loss is unknown, and so is whether it arises from genotype structure alone or from gene effects that differ between them. The same divergence has a second consequence. Genetic distance between groups increases the variance a cross between them releases. The division that weakens prediction may therefore also be where a programme finds new allelic variation. How much wider those crosses would segregate in this collection has not been estimated.

A genomic prediction must also carry across seasons, not only across groups. A line chosen on one season’s data is useful only if it ranks similarly in the next. African groundnut is grown mostly under rain-fed conditions, where the amount and timing of rain change from season to season. Genotypes that re-rank between seasons make any single-season selection less reliable, whether it is phenotypic or genomic. How strongly GINA lines re-rank between seasons has also not been measured. Where they do re-rank, a programme can respond either by modelling the genotype × season interaction or by carrying a line’s own earlier-season record forward.

If genomic predictions transfer poorly between subspecies or between seasons, loci of large effect offer an alternative, since they can be selected with markers without a training population. Mapping in biparental and nested-association populations has placed major seed-size loci on chromosomes A05 and A07 and leaf-spot loci on A03 and A05 (Luo et al. 2018; Chu et al. 2019; Gangurde et al. 2020). These populations descend from a few parents. Of their loci, only the A05 seed-size locus has been shown to hold steady in diverse germplasm in the US mini-core collection (Chu et al. 2020). Further, whether such loci segregate in both subspecies of an African breeding collection has not been tested.

Even where predictions transfer, genomic selection is worth adopting only if it delivers more genetic gain per year than the field selection it would replace. Its advantage comes mainly from a shorter breeding cycle rather than from higher accuracy per cycle (Heffner et al. 2010). For traits that are highly heritable within a trial, such as seed weight, field selection is already close to its maximum accuracy. Genomic selection can then outperform it only by shortening the cycle but this is also contingent on the training-set sizes GINA programmes can assemble.

The aims of this study were (i) to measure how much accuracy genomic prediction loses when trained on the other subspecies, and whether genotype structure explains the loss; (ii) to measure how stable genotype rankings are across two seasons in Ghana and whether modelling the genotype × season interaction or carrying a line’s own earlier-season data recovers more accuracy; (iii) to test whether loci of large effect control seed weight, pod weight and foliar disease, and whether they segregate in both subspecies; (iv) to estimate how much shorter the breeding cycle must be, at current training sizes, for genomic selection to outperform field selection on seed and pod weight and to compare how widely crosses within and between the clusters are predicted to segregate.

## 2. Materials and Methods

### 2.1 Plant material

The GINA collection comprises 1,049 groundnut breeding lines, released varieties and landraces. They were nominated by ten breeding programmes in nine countries of East, Southern and West Africa (Condé et al. 2023). The programmes and their contributions were: CSIR-SARI, Ghana (72); CSIR-CRI, Ghana (72); DARS, Malawi (81); IER, Mali (94); IIAM, Mozambique (99); INRAN, Niger (99); ISRA, Senegal (171); ITRA, Togo (99); NaSARRI, Uganda (199); and ZARI, Zambia (63). Several varieties were nominated by more than one programme. Condé et al. (2023) showed that same-named entries from different programmes can differ genetically. We treated each programme’s version as a separate accession. The collection includes 114 Senegalese Precol lines derived from interspecific crosses, and nine chromosome segment substitution lines (12CS) carrying segments of an *A. ipaensis* × *A. duranensis* synthetic (Fonceka et al. 2012; Condé et al. 2023). Condé et al. (2023) also defined a 300-line GINA core, made of 114 lines chosen by the breeders and 186 lines chosen to capture genetic diversity.

### 2.2 Genotyping

Genotyping followed Condé et al. (2023). One plant per accession was grown in the greenhouse at CERAAS, Thiès, Senegal. DNA was extracted from dried leaves of 20-day-old plants with the MATAB protocol (Risterucci et al. 2000) and purified with a Macherey-Nagel 96-well ultrafiltration kit. Accessions were genotyped with the Affymetrix Axiom_Arachis2 48K SNP array (Clevenger et al. 2018; Korani et al. 2019). Calls were made and filtered in Axiom Analysis Suite, keeping 8,911 polymorphic, high-quality markers. Of these, 6,205 had fewer than 5% heterozygous calls, as expected for inbred lines. Among the markers with more heterozygotes, 2,224 showed only two genotype classes, one of them called heterozygous. Those probes detect a locus in both subgenomes. Their “heterozygous” class was recoded as the alternate homozygote, leaving each marker to reflect polymorphism in one subgenome. Markers with more heterozygotes and three classes were removed. The final call set contains 8,429 SNPs on 1,049 accessions (8,911 - 2,706 + 2,224). Condé et al. (2023) report 8,229 SNPs for the same filtering steps, which arithmetically give 8,429, the number obtained here from the 8,911-marker file. Marker positions are on the diploid progenitor assemblies of *A. duranensis* V14167 (A subgenome) and *A. ipaensis* K30076 (B subgenome) (Bertioli et al. 2016).

### 2.3 Population structure

Ancestry was estimated with sNMF in LEA 3.18.0 (Frichot et al. 2014) for K = 2–10, with five replicates per K, regularisation α = 10 and a fixed seed. For K = 3 and K = 5, the replicate with the lowest cross-entropy was kept. Each accession was assigned to the cluster with its largest ancestry coefficient. Accessions with a largest coefficient below 0.7 were labelled admixed when needed. K = 3 was used for all downstream analyses. It separates the two subspecies from the Precol lines, and no Precol line was phenotyped, which leaves the phenotyped lines in the two subspecies clusters. To check whether the Precol lines alone create a Senegalese group, sNMF was rerun without the 111 C3 lines (938 accessions, K = 2–10, same settings). Principal components were computed on mean-imputed, centred and scaled genotypes. The partition of marker variance was quantified by analysis of molecular variance (AMOVA) in pegas 1.4, on the Euclidean distance between accessions computed from allele frequencies (genotype codes 0, 1, 2 divided by 2, missing calls mean-imputed). Two hierarchies were fitted, clusters alone and programmes nested within clusters, each with 999 permutations. Programme codes recur in more than one cluster. The nested term was therefore coded as the cluster-by-programme interaction, with every programme-within-cluster level belonging to one cluster. Pairwise *F*_ST_ between clusters used the Hudson estimator as a ratio of sums over markers (Bhatia et al. 2013). Relationships among accessions were also inferred by maximum likelihood in IQ-TREE 3.0.1. The dosage matrix was written as an alignment in which the two homozygous classes are two arbitrary bases and the heterozygote is the corresponding IUPAC ambiguity, which lets an unphased heterozygote enters the likelihood as an ambiguous state. Six markers lacking one homozygous class were dropped, leaving 8,423. The model was GTR+F+ASC, whose ascertainment term conditions each site on being variable, as a SNP array scores only polymorphic sites and includes no invariant ones. Branch support was from 1,000 ultrafast bootstrap replicates. The bootstrap did not reach the convergence criterion within its iteration cap, as expected when most tips are near-identical lines of one cultivated species. Support was measured only on the deep splits. The collection contains no wild outgroup, so the tree was midpoint-rooted, and the root position is a drawing convention rather than an inference. Trees fitted separately to the A-subgenome and B-subgenome markers were compared by the Robinson-Foulds distance and as a tanglegram (see Methods in the Supplementary Information; Supplementary Figure S1).

### 2.4 Field trials and phenotypes

The lines tested in the field were the 300-line GINA core of Condé et al. (2023). Of the 284 genotyped lines with phenotypes, 278 are core members. They were tested at the CSIR-Crops Research Institute station at Fumesua, Kumasi, Ghana (6.71° N, 1.52° W), in the semi-deciduous forest zone, which has two rainy seasons a year. S1 was the 2021 major season and S2 the 2021 minor season. Each season had a short-cycle (SC) trial of 192 entries and a long-cycle (LC) trial of 108 entries. Every trial was an alpha-lattice with three replicates, each divided into 16 incomplete blocks of 12 plots (SC) or 12 incomplete blocks of 9 plots (LC). Entries were assigned to the two trials by maturity duration, which places most *hypogaea* lines in LC and most *fastigiata* lines in SC. Eighteen agronomic traits were scored. Eight were scored in both seasons: days to first flower, days to maturity, plant height, pod length, pod width, seed length, seed width and shelling percentage. Hundred-seed weight and hundred-pod weight were scored in S2 only. In S2, each pod and seed measured value is the mean of five pods or seeds per plot, and plant height the mean of three plants. S1 records one value per plot. Every S1 value is a multiple of 0.2 mm, which points to a mean of five observations here as well, but the S1 sampling protocol was not recorded. Early leaf spot (ELS; *Passalora arachidicola*), late leaf spot (LLS; *Nothopassalora personata*) and rust (*Puccinia arachidis*) severity were scored on the 1–9 groundnut foliar-disease scale at first flowering (F), midseason (S) and harvest (E). On-station weather was not recorded. Daily weather for the site was taken instead from the NASA POWER database (NASA Langley Research Center 2026), which provides gridded reanalysis rainfall and temperature on a 0.5° × 0.625° grid. Sowing and harvest dates were from April to August for S1 and September to December for S2, and compared with the same window in 2001–2020. S1 received 674 mm of rain on 110 rain days (≥ 1 mm), close to its 2001–2020 mean of 718 ± 118 mm (mean ± SD). S2 received 804 mm, 62% above its 2001–2020 mean of 496 ± 115 mm, and its mean relative humidity was 86.5%, against 82.4 ± 2.9%. Mean daily temperature was 25.6 °C in S1 and 25.3 °C in S2 (Supplementary Figure S2). The area under the disease progress curve (AUDPC) was computed using the trapezoidal rule with unit intervals between scorings (Shaner and Finney 1977): (see Supplementary Methods for the area under the disease progress curve, the cleaning of field records and the matching of trial entries to genotypes).

### 2.5 Variance components, heritability and genotype × season interaction

Linear mixed models were fitted by restricted maximum likelihood (REML) in lme4 (Bates et al. 2015), separately for each cycle. Within each trial, the model was

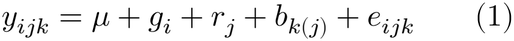

where *y_i__j__k_* is the plot value of genotype *i* in replicate *j* and incomplete block *k* of that replicate, *μ* is the trial mean, *g_i_* is the genotype effect, 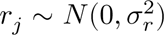 and 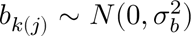 are the replicate and block effects, and 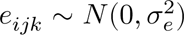 is the residual. The genotype effect was fitted as random, 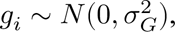 to estimate the genetic variance 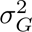 and heritability, and as fixed to obtain genotype best linear unbiased estimates (BLUEs). For the eight traits scored in both seasons, the two-season model was

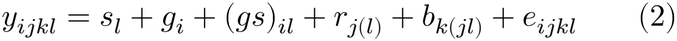

where *s_l_* is the fixed effect of season 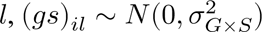 is the genotype × season interaction, *r_j_*_(*l*)_ and *b_k_*_(*jl*)_ are replicate and block effects nested within season, and the other terms are as in Equation 1. Entry-mean heritability followed Cullis et al. (2006):

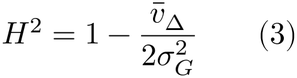

where 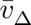 is the mean variance of the difference between two genotype best linear unbiased predictions (BLUPs), computed exactly from the inverse of the mixed-model coefficient matrix. The season-to-season genetic correlation was the type-B correlation

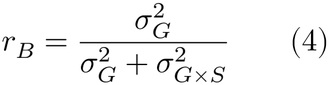

with both variances taken from Equation 2. The interaction variance 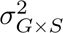 was tested against zero with a REML likelihood-ratio test, with the p-value halved for the boundary, and the 16 tests (8 traits × 2 cycles) were adjusted by Holm’s method (Holm 1979). Under this compound-symmetry model, *r_B_* is a lower bound on the season-to-season genetic correlation when the genetic variance differs between seasons and the true covariance is non-negative. It is not a bound where 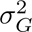 is estimated at zero.

Two checks relaxed the model’s assumptions. First, the two-season model was refitted in sommer (Covarrubias-Pazaran 2016) with a separate residual variance for each season. Second, two model-free statistics compared S1 and S2 genotype means: the Spearman rank correlation, and the share of S1 top-20% lines that stayed in the S2 top 20%. Each with a bootstrap 95% interval, chance retention is 0.20.

### 2.6 Phenotypes for association and prediction

The phenotype used downstream was the two-season genotype BLUE for the eight shared traits and the single-trial BLUE for season-specific traits. For disease, it was the mean of the two seasons’ AUDPC BLUEs within cycle. Ten lines had disease scores from S1 only. Their entries were unscored on every S2 plot. S2 had almost no genetic variance for rust (both cycles) or for LC ELS. A single S1 value is therefore not on the same scale as a two-season mean. These ten lines were left out of all disease analyses, which use the 274 lines scored in both seasons. Subspecies means of these phenotypes were compared with a linear model of the phenotype on trial and subspecies, with the F-test of the subspecies term Holm-adjusted across the 13 traits. Each trait was standardised within cycle, 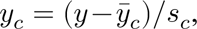 where 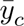 and *s_c_* are the mean and standard deviation of the BLUEs in cycle *c*. This puts SC and LC on one scale and prevents the difference in cycle means, which is confounded with subspecies, from acting as signal. For association and prediction, the genotype matrix was restricted to the 284 phenotyped lines and to markers anchored on the 20 chromosomes, which left 7,696 of the 8,429 markers and dropped 733 on scaffolds. Markers with minor allele frequency (MAF) below 0.05 in these lines were removed, leaving 7,681 markers. The MAF filter was re-applied within each analysed subset. A trait scored on fewer lines has slightly fewer markers. The scans on the 274 lines scored in both seasons used 7,678. Missing calls were mean-imputed. The genomic relationship matrix followed VanRaden (2008, method 1),

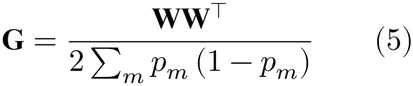

where **W** contains the allele counts (0, 1, 2) centred by *2p_m_* and *p_m_* is the allele frequency at marker *m*.

### 2.7 Genomic prediction between subspecies

Genomic best linear unbiased prediction (GBLUP) was fitted with the mixed.solve function of rrBLUP (Endelman 2011), with cycle as a fixed effect and G as the covariance of the genetic values. A paired design isolated the subspecies contrast. The lines of the target subspecies were split into five folds, and each test fold was predicted twice. The within-subspecies model was trained on the remaining target folds, subsampled to *n*_train_ lines. The cross-subspecies model was trained on *n*_train_ random lines of the other subspecies. Here *n*_train_ is the smaller of the number of target lines in the training folds and the number of lines of the other subspecies. It was 72–78 when the target was C1 and 91–97 when it was C2. These are fold-level minima. Supplementary Table S1 gives the per-test value, which ranges from 73 for C1 targets. C1 contains 98 distinct phenotyped lines and C2 186 (91 and 183 for seed weight, pod weight and disease). Predictive ability was the Pearson correlation between prediction and *y_c_* in the test fold. We use predictive ability for this correlation throughout. Accuracy of selection, the correlation between the predicted and the true breeding value, is used only in the gain-per-year projection, where *r*_GS_ and *r*_PS_ enter the breeder’s equation. For split *j* (one fold of one repeat), the paired difference in predictive ability was *d_j_* = *r*_within,*j*_ – *r*_cross,*j*_, over *J* = 100 splits (20 repeats × 5 folds). Repeats re-split the same lines. The spread of *d_j_* therefore omits sampling variance between datasets. Inference therefore used the corrected resampled t-test (Nadeau and Bengio 2003):

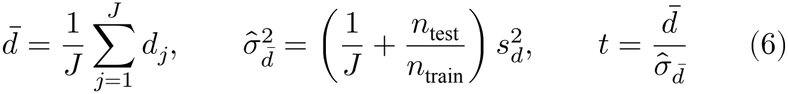

where 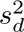 is the sample variance of the *d_j_* and *n*_test_ and *n*_train_ are the mean test and training sizes. The statistic *t* was referred to a *t* distribution with *J* – 1 degrees of freedom, and the 95% interval was 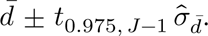. Holm’s method adjusted across the 26 tests of each design (all tests in Supplementary Table S1). The correction assumes that training sets are random subsets. When C2 is the target, the cross arm trains on every C1 line in every fold, which may make its intervals too narrow. Single tests have low power. The primary evidence is whether the sign of *d̄* is consistent across traits, designs and models. Subspecies and cycle are confounded. A second design kept all lines within one trial. In the LC trial, with C1 as target, the within model used 20 C1 lines and the cross model the 20 C2 lines. In the SC trial, with C2 as target, the within model used 16–17 C2 lines and the cross model the 16–17 C1 lines. This design was run for 50 repeats × 5 folds. Its cross sets are the same small group of lines in every repeat, and many of them are admixed (11 of 20 LC C2 lines and 8 of 17 SC C1 lines have largest ancestry < 0.7), and it tests direction only. Three further checks repeated the paired design with BayesB, with reproducing kernel Hilbert space (RKHS) regression and on non-admixed lines only, and a fourth added the other subspecies to a within-subspecies training set. Their settings are in the Supplementary Methods.

### 2.8 Why accuracy is lost: genetic correlation, LD phase and simulation

We attempted to estimate the between-subspecies genetic correlation with a bivariate GBLUP in BGLR (12,000 iterations, 2,000 burn-in, thin 10). It used separate C1 and C2 columns of each trait, an unstructured genetic covariance and a diagonal residual covariance. As a positive control, the same model was fitted to two random halves of C2, where the true value is 1. With no line shared between the two columns, the parameter is not identifiable, and we report it only as a negative check. LD-phase consistency (de Roos et al. 2008) was the correlation of signed r between C1 and C2 across marker pairs, by distance bin. Pairs were on the same chromosome within 2 Mb. Precol and 12CS lines were excluded. The primary analysis used markers with MAF ≥ 0.05 in both groups, and compared C1 (293 lines) with two size-matched random C2 subsets. A check used MAF ≥ 0.10 and all lines, with two random halves of C1 as the reference. A semi-simulation measured how much predictive ability genotype structure alone removes. On the real genotypes of the 284 phenotyped lines (98 C1, 186 C2), *n_Q_* markers were drawn as causal and removed from the predictor set. At causal marker m, the effects in the two subspecies, *β*_1*m*_ and *β*_2*m*_, were drawn from a bivariate standard normal distribution with correlation *ρ.* The phenotype of line *i* in subspecies *c* was

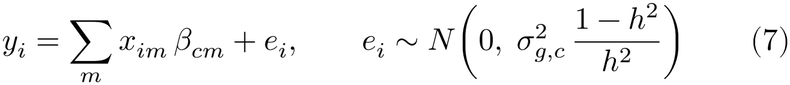

where *x_im_* is the allele count and 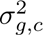 is the variance of the genetic values in subspecies *c*, giving a heritability of *h*^2^ within each subspecies. The paired within/cross design above was then run with GBLUP. The grid was *n*_*Q*_ ∈ {10, 50, 200, 1000} × ℎ^2^ ∈ {0.3, 0.6} × *ρ* ∈ {1, 0.5, 0} × two targets, with 20 replicates per scenario. For each scenario s, the ratio of mean accuracies 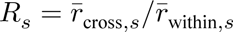 was modelled as

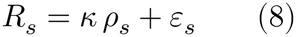

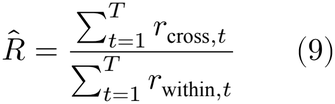

where *r*_within,*t*_ and *r*_cross,*t*_ are the mean predictive abilities of test *t,* computed over all *T =* 26 observed tests and over the *T* = 4 seed- and pod-weight tests. Reference distributions at *ρ* = 1, 0.5 and 0 were built from simulated replicates (10,000 draws each) in a way that respects two dependencies among the observed tests. A trait’s two targets come from one phenotype. Both were taken from the same simulated replicate. The 13 traits are correlated, with an effective number of 9– 12 on the cleaned data (Nyholt 2004; Li and Ji 2005), estimated within each subspecies. Each draw pooled 8 or 11 independent paired replicates, which covers the conservative end of that range. Seed and pod weight (phenotypic correlation 0.73–0.82 within subspecies) were treated as one effective trait. A sensitivity restricted the reference to *h*^2^ = 0.3, the simulated value closest to the observed within-subspecies accuracy. Single-trait observed ratios are listed in Supplementary Table S2. A forward simulation of a *fastigiata* breeding programme is described in Supplementary Note 1. No setting reproduced both the observed accuracy and the observed genomic heritability. It serves as an illustration only.

### 2.9 Genome-wide association

Each marker was tested with an EMMAX-type mixed model with variance components estimated once (P3D) (Kang et al. 2010; Zhang et al. 2010). The model for marker *m* was

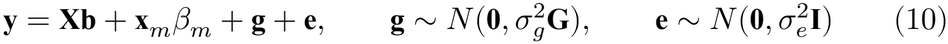

where **y** is the vector of standardised phenotypes *y_c_,* **X** contains the fixed covariates with effects **b**, ***x****_m_* contains the allele counts at marker *m* with effect *β_m_,* and **g** is the polygenic effect. The variances were estimated once by maximum likelihood in rrBLUP (Endelman 2011) under the model without **x***_m_,* and each marker was tested for *β_m_* = 0 by a generalised least-squares (GLS) *F* test. In the model without a subspecies term (K), **X** held an intercept, cycle and k principal components of G, with k chosen by BIC. The primary model (Q+K) also included subspecies as a fixed effect. The top markers of the K model had alleles almost private to one subspecies. Subspecies was coded two ways, as the K = 3 cluster label and as the continuous sNMF ancestry coefficients. Results are reported for all three models, and inference is based on the two Q+K models (n = 274 for all five traits). The genome-wide 5% threshold was the 95th percentile of the maximum – log_10_*p* under the null model, according to Churchill and Doerge (1994). Phenotypes are not exchangeable under kinship, which makes raw phenotype permutation invalid here. Two valid nulls were used instead, a parametric bootstrap from the fitted null mixed model and a permutation of whitened null-model residuals (Abney 2015), each with 10,000 draws (Supplementary Methods). A marker was called significant if it passed its trait’s genome-wide 5% threshold under both nulls in both Q+K codings. A significant locus survived correction across traits if the larger of its two *p*_GW_ values was below 0.01 (Bonferroni, 0.05 over five traits). A top marker with *p*_GW_ < 0.10 under both nulls was called suggestive, separately for each coding. The inference rule, the five-trait family and the subspecies term were fixed after the exploratory scans had been seen. The five traits (hundred-seed weight, hundred-pod weight, ELS, LLS, rust) are the main breeding targets of the GINA programmes. They were chosen after an exploratory scan of all 18 traits in each cycle and of each subspecies, which is not part of the inference family (Supplementary Note 2; Supplementary Table S3). Power for the GLS *F* test, the chance of a suggestive result arising among five traits, the BLINK and FarmCPU cross-checks and the four robustness checks on each top marker are set out in the Supplementary Methods. For each top marker, allele frequencies were computed in C1, C2 and C3 over all 1,049 accessions. Marker effects were estimated within C1 and within C2 with kinship in the model. Effect heterogeneity was tested with

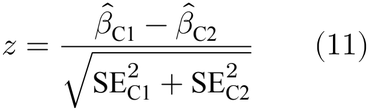

where 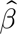 and SE are the effect estimate and its standard error in each subspecies, and *z* was referred to the standard normal distribution. The test was interpreted only where the allele had frequency ≥ 0.05 in both subspecies. Gene models within ±500 kb of each top marker were listed from the *A. duranensis* V14167 and *A. ipaensis* K30076 annotations. The window matches the within-subspecies LD half-decay distance of 441–731 kb. The pooled-panel half-decay (1.86 Mb) is inflated by allele-frequency differences between subspecies and does not measure the LD that links a marker to a nearby gene.

### 2.10 Training-set size and gain per year

Learning curves were built within each subspecies over 30 repeats, each with a new random test set of 20 C1 or 40 C2 lines. Predictive ability (PA), the correlation between prediction and phenotype, was fitted by non-linear least squares to the expectation of Daetwyler et al. (2008):

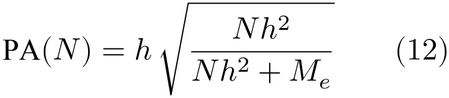

where *N* is the number of training lines, *h*^2^ is the heritability and *M_e_* is the effective number of independent chromosome segments. The curve was fitted in two ways. In the first, *h*^2^ was fixed at the within-subspecies genomic heritability and only *M_e_* was fitted. In the second, *h*^2^ and *M_e_* were both fitted freely. The 30 repeats reuse the same lines. A bootstrap over them would be pseudoreplicated, and we give no interval. The observed curves are nearly flat. We report projections to N = 300 and 500 only as the range between the two fits, and only for *fastigiata*, where 500 lines is 3.5 times the largest training set (it would be 7 times for *hypogaea*). For seed and pod weight, the annual response to genomic selection (GS) was compared with that to phenotypic selection (PS). With the response per year *R* = *irσ_G_/L,* and equal selection intensity *i* and genetic standard deviation *σ_G_* for both methods,

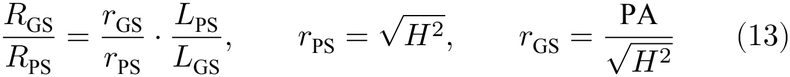

where *r* is the accuracy of selection and *L* is the cycle length in years. Setting Equation 13 to 1 gives the break-even cycle-length ratio *L*_PS_/*L*_GS_ = *r*_PS_/*r*_GS_, the factor by which the genomic cycle must be shorter for equal gain per year. At current training size, PA is the learning-curve value at the largest training set (71 C1 or 143 C2 lines), and projections use the fitted curves. The comparator is field selection on replicated entry means in the target season, the most accurate form of phenotypic selection. The repeats reuse the same lines, leaving the break-even ratios without a valid interval. The other traits were excluded from this calculation. Their large 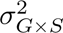 makes the two-season mean a mixture of genotype and shared season response, and 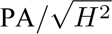 then exceeds 1.

### 2.11 Supporting analyses

Candidate crosses were compared on two quantities. Pairwise identity-by-state distance was the Manhattan distance between dosage vectors divided by twice the number of markers, on the mean-imputed matrix. Expected progeny variance was the Mendelian sampling variance 0.5(*G_ii_*+*G_jj_* – *2G_i__j_*), taken from a genomic relationship matrix built on the same imputed dosages (VanRaden 2008). Thirty parents were drawn at random from each cluster with a fixed seed, giving 435 pairs within a cluster and 900 between a pair of clusters. No cross was made. These are properties of the parents’ marker genotypes and not observed progeny (Supplementary Table S20). The reaction-norm and multi-trait season models, the four-trait disease correlation model, the core comparison and the climate association are given in the Supplementary Methods.

### 2.12 Software and reproducibility

Analyses used R 4.4.2 with data.table 1.18.2.1, lme4 1.1-35.1, emmeans 1.10.0, sommer 4.4.5, rrBLUP 4.6.3, BGLR 1.1.4, GAPIT 4.1.0, LEA 3.18.0, vegan 2.7-3, terra 1.9-27, sf 1.1-0, pegas 1.4, ape 5.8.1, ggplot2 4.0.3 and patchwork 1.3.2. Weather summaries and figure assembly used Python 3.12.3 with matplotlib 3.10.9. Each analysis has a script, a log and a README with the exact commands and parameters (see Data availability).

## 3. Results

### 3.1 The collection splits by subspecies, then by programme history

The first principal component explained 36.1% of genotypic variance and separated *hypogaea* from *fastigiata* (mean scores -82.2 for C1 and +34.6 for C2). The second explained 8.1% and isolated the Precol lines (+63.6; Fig. 1a). At K = 3, sNMF assigned 293 accessions to C1 (*hypogaea*), 645 to C2 (*fastigiata*) and 111 to C3 (Precol) (Fig. 1b). Without the Precol lines, K = 3 kept the *hypogaea* cluster (290 of its 301 members were C1 lines) and split *fastigiata* in two. The 60 cultivated Senegalese lines spread across all three clusters, 35 of them with *hypogaea* and 25 with the two *fastigiata* groups, and no cluster was specific to Senegal.

**Figure 1.**
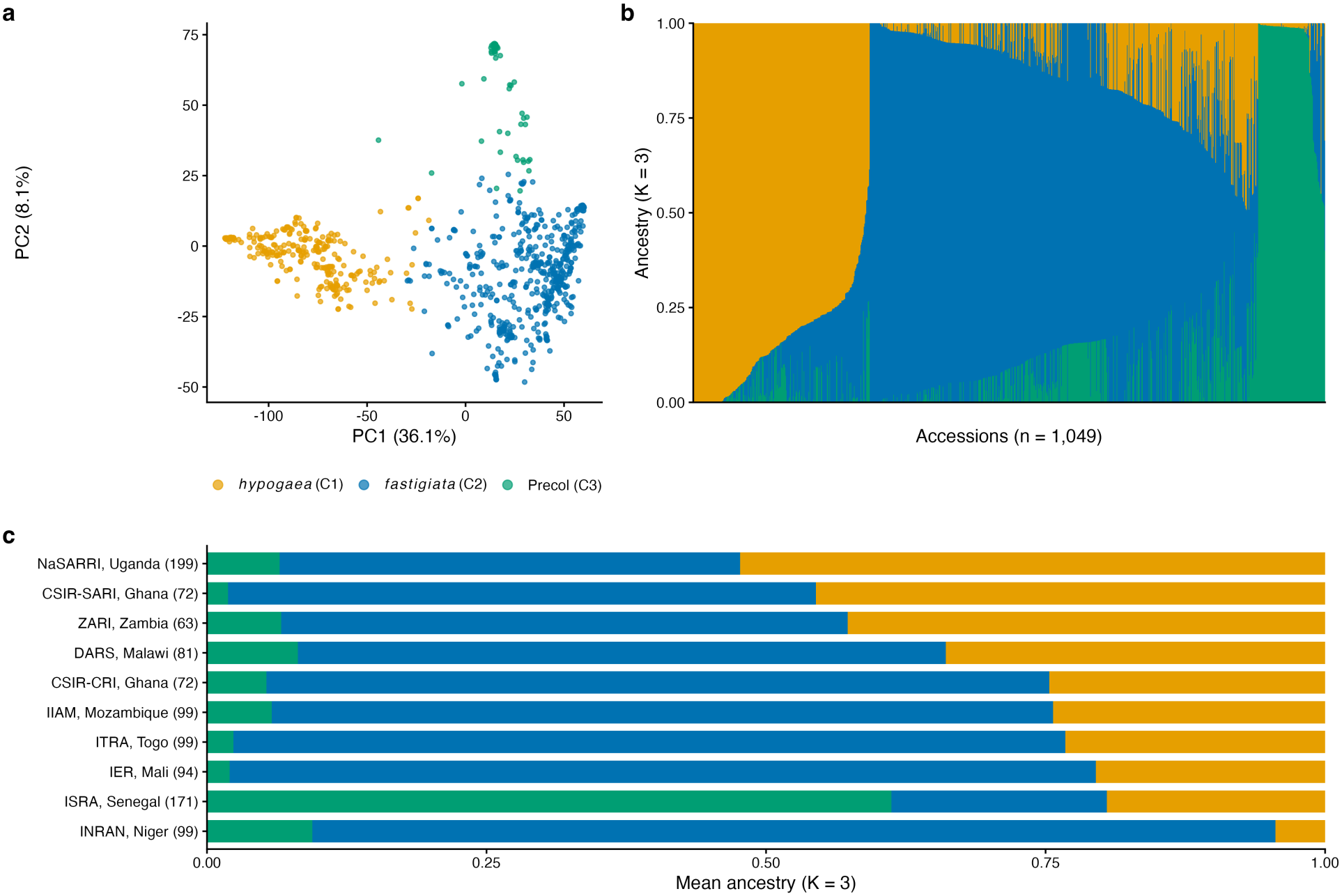
Population structure of the GINA collection. (a) First two principal components of the 8,429-SNP genotypes for 1,049 accessions, coloured by the K= 3 sNMF cluster of largest ancestry: C1, *hypogaea*; C2, *fastigiata*; C3, Senegalese Precol lines. Percentages give the share of genotypic variance explained. (b) K = 3 ancestry coefficients for each accession, sorted by cluster and then by largest coefficient. (c) Mean K = 3 ancestry of the accessions contributed by each programme, ordered by *hypogaea* ancestry. Labels give the institute, the country and the number of accessions.

The K= 5 solution matched the five STRUCTURE groups of Condé et al. (2023) cluster for cluster (Supplementary Note 3). The same three groups separate on a maximum-likelihood tree of the array markers, with the Precol lines on a single deep branch (Fig. 2). Trees fitted to the A-subgenome and B-subgenome markers separately share few splits (Robinson-Foulds distance 1,714 of 2,092 possible, normalised 0.819; Supplementary Figure S1), yet each recovers the same three clusters. Mean ancestry differed between the contributing programmes (Fig. 1c). *Hypogaea* ancestry was highest in the Ugandan (NaSARRI, mean Q1 0.52, n = 199), Ghanaian CSIR-SARI (0.46, n = 72) and Zambian (ZARI, 0.43, n = 63) collections and lowest in the Nigerien collection (INRAN, 0.04, n = 99), which was almost entirely *fastigiata*. Senegalese accessions had a mean Precol ancestry of 0.61 (n = 171). Genotype showed no detectable association with the climate of the nominating country once ancestry was conditioned out. A partial redundancy analysis explained 1.39% of genotypic variance, which an exact permutation of the nine country climate records placed at p = 0.52, against p = 0.001 from a naive permutation over accessions (Supplementary Note 4).

**Figure 2.**
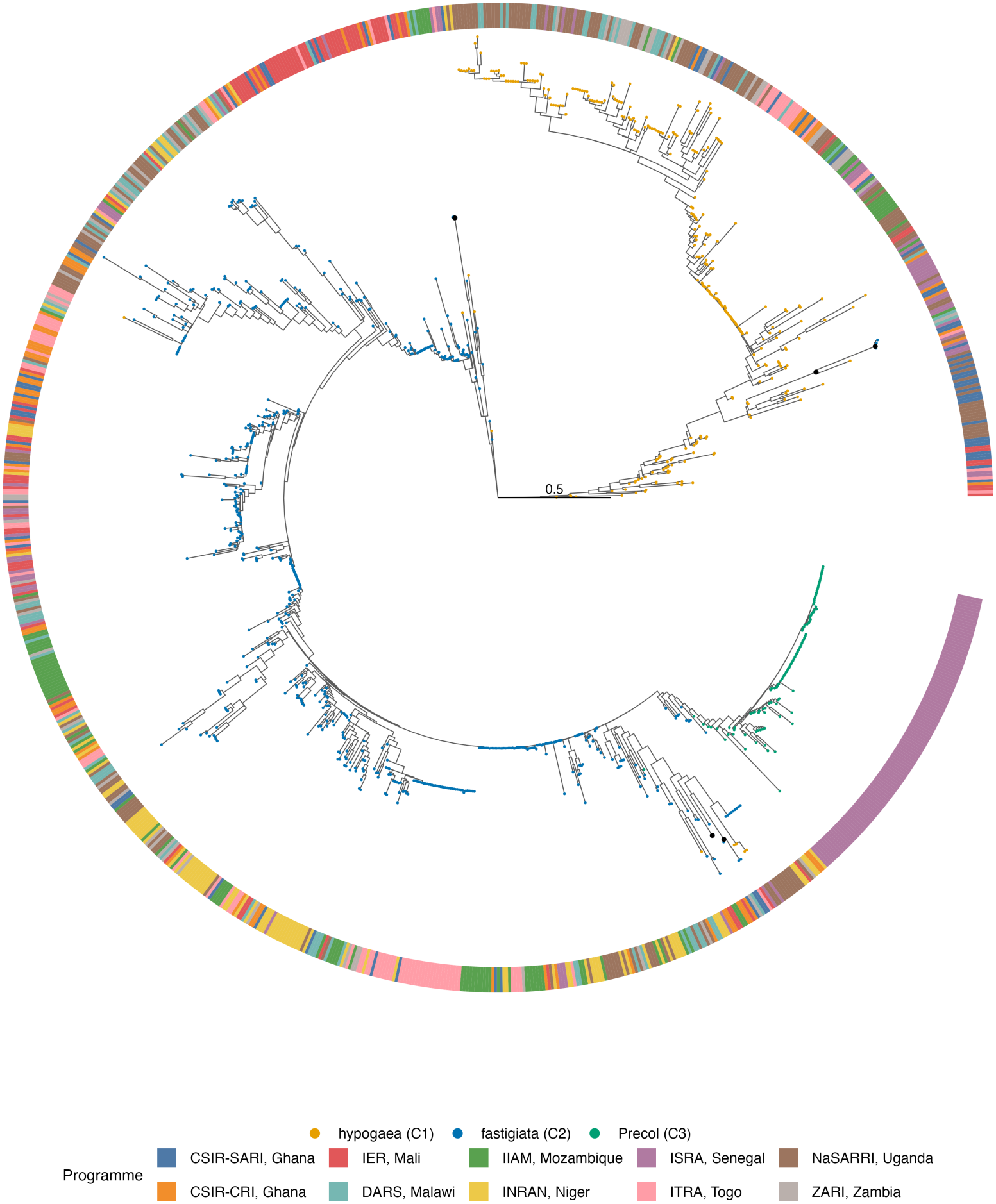
Maximum-likelihood tree of the 1,049 GINA accessions. Tip colour gives the K = 3 sNMF cluster, *hypogaea* (C1), *fastigiata* (C2) and Precol (C3). The outer ring gives the programme that nominated each accession. Black points mark deep splits with at least 95% bootstrap support. The scale bar is 0.5 substitutions per site. The panel holds no outgroup. Every accession is cultivated *A. hypogaea*, and the tree is midpoint-rooted. Trees inferred separately from the A-subgenome and B-subgenome markers are compared in Supplementary Figure S1.

### 3.2 Prediction trained on the other subspecies is less accurate

Random five-fold cross-validation over all phenotyped lines (274–283 per trait) gave predictive abilities of 0.38 for hundred-seed weight (0.33–0.41 across cross-validation repeats) and 0.42 for hundred-pod weight. Pod length reached 0.47. Rust, ELS, LLS and plant height had abilities of 0.36–0.42. Days to first flower, days to maturity, pod width and seed length had 0.24–0.33, and seed width and shelling percentage 0.22 and 0.11.

In the paired design, the within-subspecies model was more accurate than the cross-subspecies model in 25 of 26 trait × target tests, with a mean difference in predictive ability of 0.16 (Table 1; Fig. 3a, b). The one exception, shelling percentage in *hypogaea*, was a trait whose within-subspecies accuracy was itself below zero (-0.12). Individual tests had low power. Under the corrected resampled t-test, the 95% interval excluded zero in 5 of 26 tests. These were pod length in both subspecies, pod weight and shelling percentage in C2, and seed width in C1. One, pod length in *fastigiata*, remained after Holm adjustment (p = 0.005), although for *fastigiata* targets the intervals may be too narrow (see Methods). For hundred-seed weight the loss in predictive ability was small when predicting *hypogaea*, with 0.39 within against 0.32 cross (difference 0.07, -0.16 to 0.29). It was larger when predicting *fastigiata*, with 0.32 against 0.18 (difference 0.14, -0.09 to 0.37). Hundred-pod weight lost 0.19 (C1) and 0.26 (C2; 0.03 to 0.48). For seed width and shelling percentage, cross-trained accuracy was below zero in both subspecies (-0.02 to -0.13). Those models ranked lines no better than chance.

**Figure 3.**
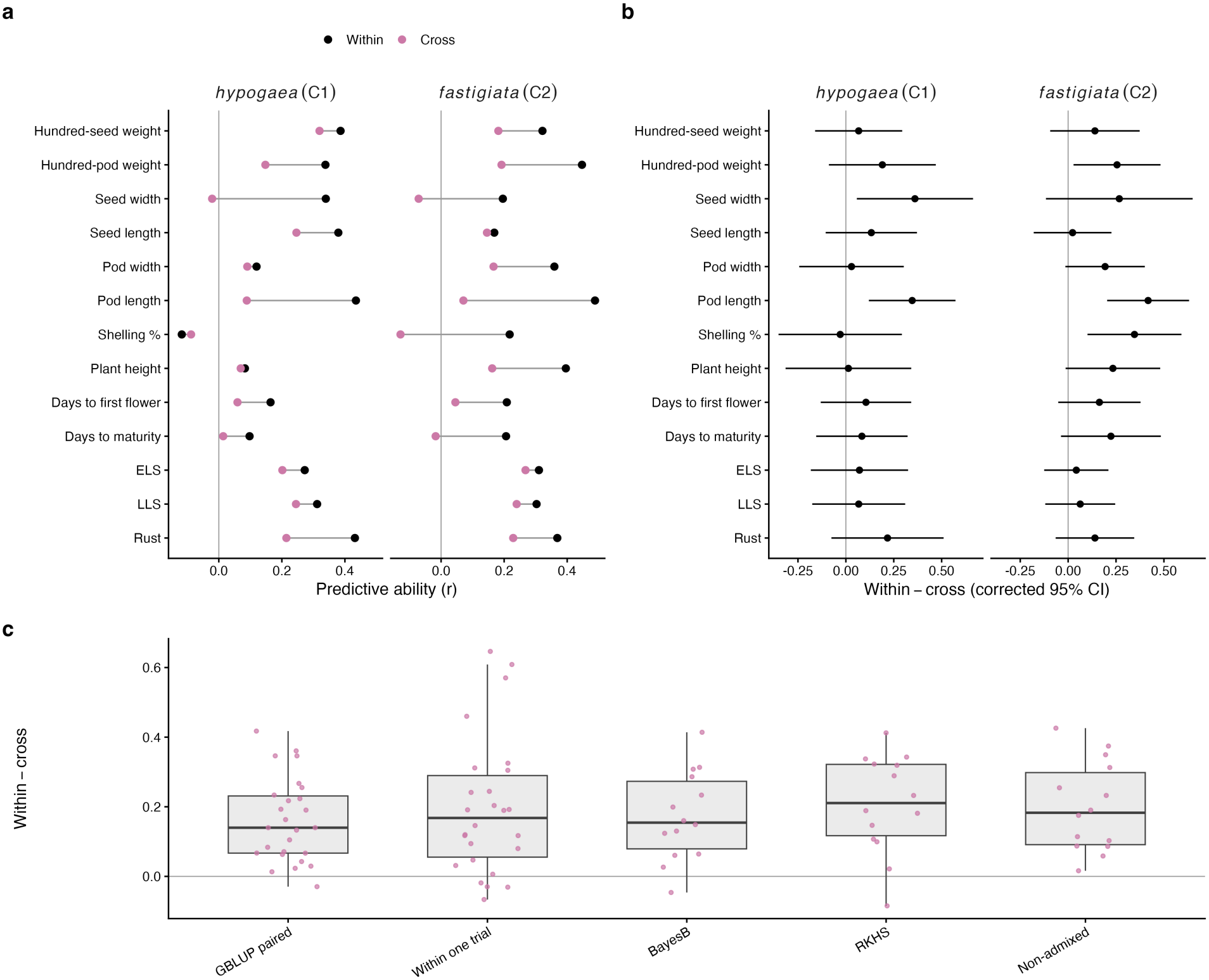
Genomic prediction trained on the other subspecies is less accurate. (a) Predictive ability (correlation between prediction and observed phenotype) within subspecies (black) and between subspecies (purple) for 13 traits and two target subspecies, in the paired design with matched training size (20 repeats × 5 folds). (b) Within - cross difference with its 95% interval from the corrected resampled t-test (Nadeau and Bengio 2003). (c) Within - cross differences across five designs and models: the paired GBLUP design (26 tests), the within-trial design (26), BayesB (14), RKHS (14) and GBLUP on non-admixed lines (14). Boxes give the median and interquartile range, whiskers reach the furthest difference within 1.5 times the interquartile range, and each point is one trait-by-target difference. In all, 87 of 94 differences are positive. ELS, early leaf spot; LLS, late leaf spot; RKHS, reproducing kernel Hilbert space regression.

**Table 1.** Within- and cross-subspecies predictive ability in the paired design with matched training size (20 repeats × 5 folds). Within, trained on the target subspecies. Cross, trained on the other subspecies. The difference is given with its 95% interval, p-value and Holm-adjusted p-value from the corrected resampled t-test (Nadeau and Bengio 2003). C1, hypogaea; C2, fastigiata.

| Trait | Target | Within | Cross | Within − cross (95% CI) | p | p (Holm) |
|---|---|---|---|---|---|---|
| Hundred-seed weight | C1 | 0.39 | 0.32 | 0.07 (−0.16, 0.29) | 0.561 | 1.000 |
| Hundred-seed weight | C2 | 0.32 | 0.18 | 0.14 (−0.09, 0.37) | 0.238 | 1.000 |
| Hundred-pod weight | C1 | 0.34 | 0.15 | 0.19 (−0.09, 0.47) | 0.179 | 1.000 |
| Hundred-pod weight | C2 | 0.45 | 0.19 | 0.26 (0.03, 0.48) | 0.028 | 0.615 |
| Pod length | C1 | 0.43 | 0.09 | 0.35 (0.12, 0.57) | 0.0030 | 0.076 |
| Pod length | C2 | 0.49 | 0.07 | 0.42 (0.20, 0.63) | 1.9e−04 | 0.0050 |
| Seed width | C1 | 0.34 | −0.02 | 0.36 (0.06, 0.66) | 0.020 | 0.467 |
| Seed width | C2 | 0.20 | −0.07 | 0.27 (−0.12, 0.65) | 0.170 | 1.000 |
| Trait | Target | Within | Cross | Within − cross (95% CI) | p | p (Holm) |
| Shelling % | C1 | −0.12 | −0.09 | −0.03 (−0.35, 0.29) | 0.856 | 1.000 |
| Shelling % | C2 | 0.22 | −0.13 | 0.35 (0.10, 0.59) | 0.0061 | 0.146 |

Adding the other subspecies to a full within-subspecies training set made no detectable difference to predictive ability on average (Supplementary Table S4). On matched folds, the pooled model differed from the within-subspecies model by +0.001, and 15 of 26 differences were positive. Several intervals were wide (lower limits down to -0.27 for *hypogaea* targets), leaving moderate effects in either direction possible. Seed weight gained in both subspecies (+0.06 in C1, +0.07 in C2). Only the C2 interval excluded zero (0.01 to 0.12), and neither gain survived Holm adjustment. With a subspecies fixed effect, the pooled model gave the same result (mean +0.003, 15 of 26 positive).

The direction of the gap did not depend on the confounding of subspecies with trial. With all lines inside one trial and training sets of only 16–20 lines, the within-subspecies model was more accurate in 22 of 26 tests (mean difference 0.20), although only 2 of 26 corrected intervals excluded zero (LC pod weight and LC seed length). The direction held in each trial separately (10 of 13 traits in SC, 12 of 13 in LC). In LC the cross models were often negative rather than merely weaker, and that count depends on a weaker comparison. In SC, for example, pod length was 0.45 within against 0.14 cross. Cross matched or exceeded within in four tests: SC pod weight, LC plant height, SC pod width and SC LLS.

The gap was also consistent across prediction models (Supplementary Table S5). BayesB, which allows a few large-effect loci, showed a positive gap in 13 of 14 tests (mean 0.17). RKHS, a non-additive similarity model, did so in 13 of 14 (mean 0.21), and GBLUP on non-admixed lines in 14 of 14 (mean 0.20). The one exception for BayesB and for RKHS was plant height in *hypogaea*. Across the five designs and models, 87 of 94 within - cross differences were positive (Fig. 3c). These tests share lines and are not independent. We attach no combined p-value to that count.

Rows show the seed- and pod-weight traits and every trait with at least one interval excluding zero, with both targets for each. The full set of 26 tests in both designs is given in Supplementary Table S1. One test (pod length, C2) remains significant after Holm adjustment across the 26 tests of the design.

### 3.3 Across traits, the loss exceeds what genotype structure alone produces

Within 100 kb, LD phase was almost identical in the two subspecies (consistency 0.98; Fig. 4a). Beyond 250 kb, close to the array’s average marker spacing, it fell to 0.79–0.87, whereas two disjoint *fastigiata* subsets matched to C1 in size stayed at ≥ 0.99. The check with all lines and MAF ≥ 0.10 agreed. Consistency between subspecies was 0.97 at 0–100 kb and 0.87–0.91 beyond, against 0.98–1.00 at every distance between two halves of *hypogaea* (Supplementary Table S6).

**Figure 4.**
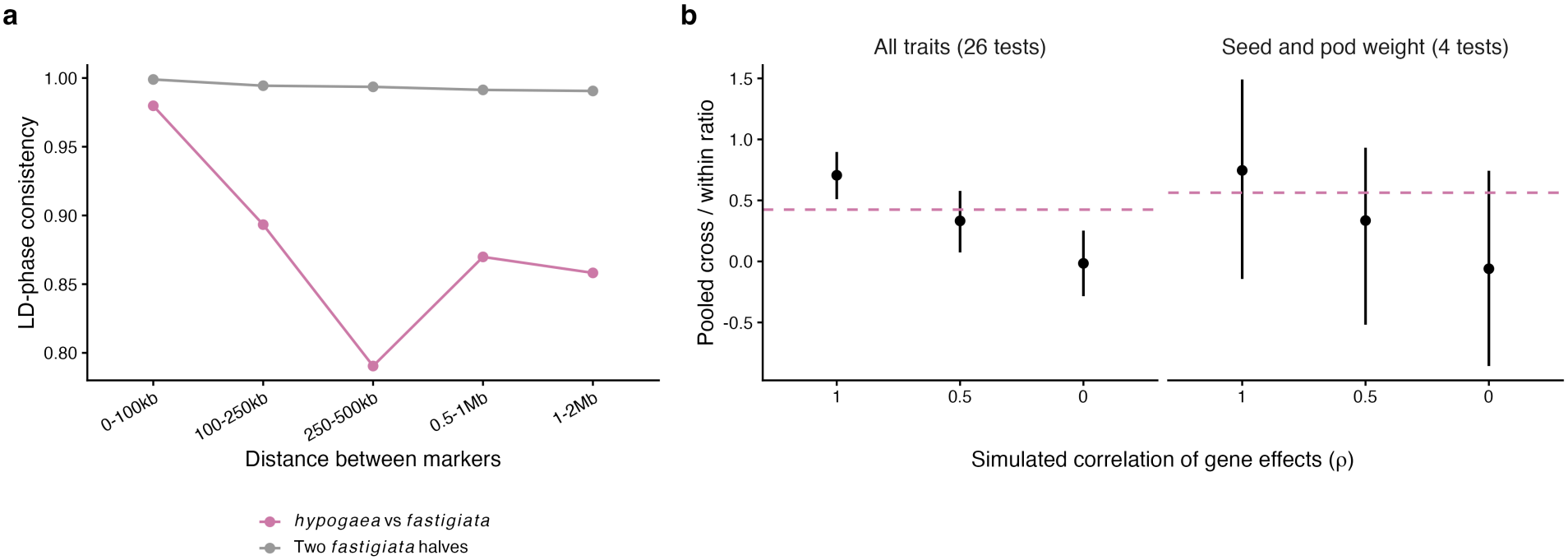
Why accuracy is lost between subspecies. (a) Consistency of linkage-disequilibrium phase (correlation of signed r across marker pairs) between *hypogaea* and *fastigiata* (purple) and between two disjoint random subsets of *fastigiata* matched to *hypogaea* in size (grey), by distance between markers. (b) Pooled cross/within accuracy ratio observed in the data (dashed purple line) against semi-simulation reference distributions at three values of the correlation of gene effects between subspecies *(ρ).* Points are means and bars 95% ranges of 10,000 draws that respect the dependence between tests (Table 2). Lacking a genotype × trial term, the *ρ* =1 reference probably overstates what structure alone leaves for the observed cross arm.

The genetic correlation between subspecies could not be estimated. Its positive control, whose true value is 1, returned only 0.42–0.58, since the two groups share no lines.

The within-trial design did not settle whether genotype × trial interaction adds to the loss. In SC, with *fastigiata* as target, cross-subspecies prediction kept 62% of within-subspecies predictive ability (0.15 vs 0.24), more than the 37% kept for *fastigiata* in the paired design. In LC, with *hypogaea* as target, cross-subspecies predictive ability was negative on average (-0.09 vs 0.22 within). The within-trial training sets were small (16–20 lines, against 72–97 in the paired design), the cross/within ratio depends on training size, and the cross sets were partly admixed. Neither result therefore has a simulation reference, and the two point in opposite directions. Cross-subspecies predictive ability was negative for 10 of 13 traits in LC, on a fixed 20-line training set.

A single trait’s ratio could not be classified. For one dataset of this size and one cross-validation split, the 95% range of the simulated ratio was –0.05 to 1.54 at **ρ** = 1 and –1.02 to 1.01 at **ρ** = 0. The two ranges overlapped almost entirely. In the semi-simulation with identical gene effects in both subspecies (**ρ** = 1), cross-subspecies prediction kept on average 63-77% of within-subspecies predictive ability, depending on architecture, heritability and target. The relationship cross/within ≈ *κ* · **ρ** fitted the 48 scenario means well (through-origin slope *κ* = 0.70, free intercept –0.014, R^2^ = 0.85).

Pooled over all 26 observed tests, cross-subspecies prediction retained 42% of within-subspecies predictive ability (mean cross / mean within = 0.42; Table 2; Fig. 4b). Under identical effects, the simulated pooled ratio averaged 0.69–0.71, and its 95% range (0.43–0.96 across reference settings) excluded the observed value in every setting, narrowly in the h^2^ = 0.3 sensitivity (lower limit 0.431 against 0.424). The observed value fell inside the half-shared range (ρ = 0.5) and above the unrelated-effects range (ρ = 0; upper limit 0.21-0.29). Across traits, the observed loss was therefore larger than that produced by genotype structure alone. The simulation models none of the mechanisms that could produce the extra loss. Seed and pod weight alone gave a pooled ratio of 0.56, but for these traits the reference ranges were too wide to separate any of the three scenarios (across reference settings, ρ =1: –0.25 to 1.58; ρ = 0: –1.18 to 0.90). Single-trait ratios are given in Supplementary Table S2 without classification.

**Table 2.** Pooled cross/within predictive-ability ratio, mean(cross)/mean(within), against semi-simulation reference distributions of the same statistic at three values of the between-subspecies correlation of gene effects (ρ). Each reference draw takes a trait’s two targets from one simulated replicate and pools 8 (all traits) or 1 (seed and pod weight, treated as one effective trait) independent replicates, 10,000 draws. Values are mean (95% range) over all simulated architectures. With h^2^ restricted to 0.3, or with 11 effective traits, the ρ = 1 range for all traits still excluded the observed value (lower limits 0.431 and 0.475–0.539). The simulation has no genotype × trial term, which probably makes the ρ = 1 reference overstate what structure alone leaves for the observed cross arm. Single-trait ratios are in Supplementary Table S2.

| Test set | Tests (effective traits) | Observed | *ρ* = 1 | *ρ* = 0.5 | *ρ* = 0 |
|---|---|---|---|---|---|
| All traits | 26 (8) | 0.42 | 0.71 (0.51, 0.90) | 0.33 (0.07, 0.58) | −0.02 (−0.28, 0.25) |
| Seed and pod weight | 4 (1) | 0.56 | 0.75 (−0.14, 1.49) | 0.33 (−0.52, 0.93) | −0.06 (−0.86, 0.74) |

### 3.4 Seed size and phenology differ between subspecies, and rankings shift between seasons

After adjustment for trial, *hypogaea* lines had heavier seeds than *fastigiata* lines (hundred-seed weight 5.3 g heavier), longer seeds (1.2 mm) and longer pods (1.9 mm), and flowered and matured later (1.4 and 2.5 days; Fig. 5, Table 3). *Fastigiata* lines were 3.5 cm taller and had higher ELS and LLS AUDPC (by 0.36 and 0.52). Pod weight, pod width, seed width, shelling percentage and rust did not differ between subspecies after Holm adjustment.

**Figure 5.**
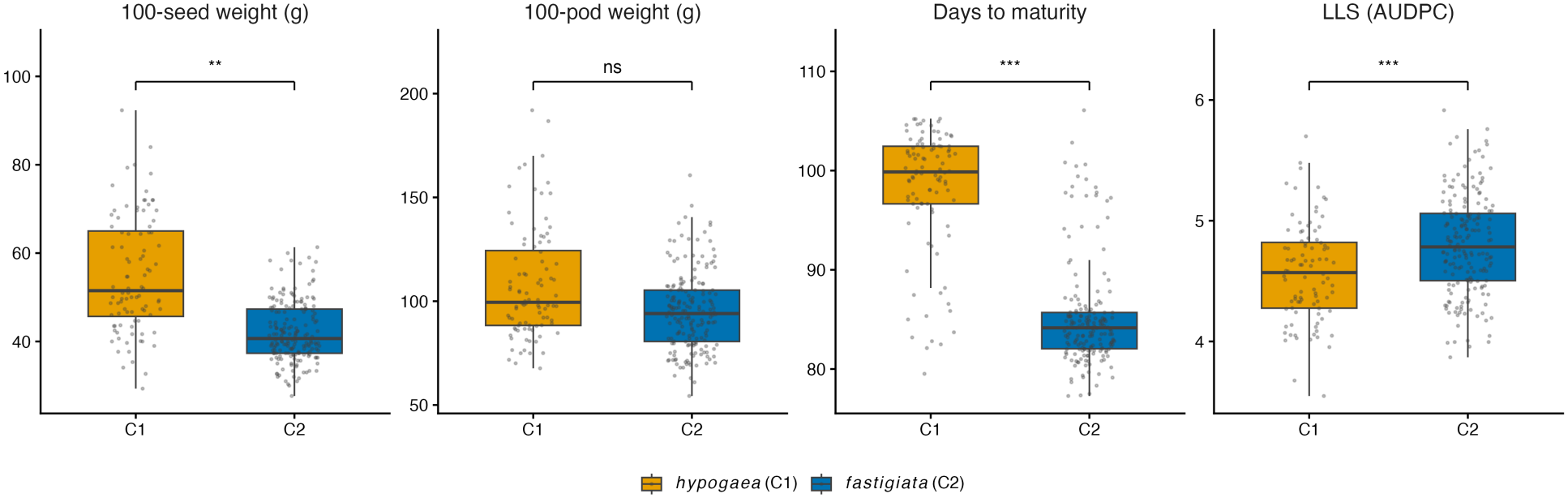
Distribution of four phenotypes in the two subspecies, the two selection targets, maturity and one foliar disease. The remaining nine traits are in Supplementary Figure S3. Values are two-season BLUEs for the eight traits scored in both seasons, season-2 BLUEs for hundred-seed and hundred-pod weight, and the two-season mean of the AUDPC BLUEs for disease. C1, *hypogaea*. C2, *fastigiata*. AUDPC, area under the disease progress curve. ELS, early leaf spot. LLS, late leaf spot. Brackets give the Holm-adjusted p-value of the subspecies term, adjusted across all 13 traits. ***, p < 0.001. **, p < 0.01. *, p < 0.05. ns, not significant. Trial-adjusted differences and tests are in Table 3.

**Table 3.**
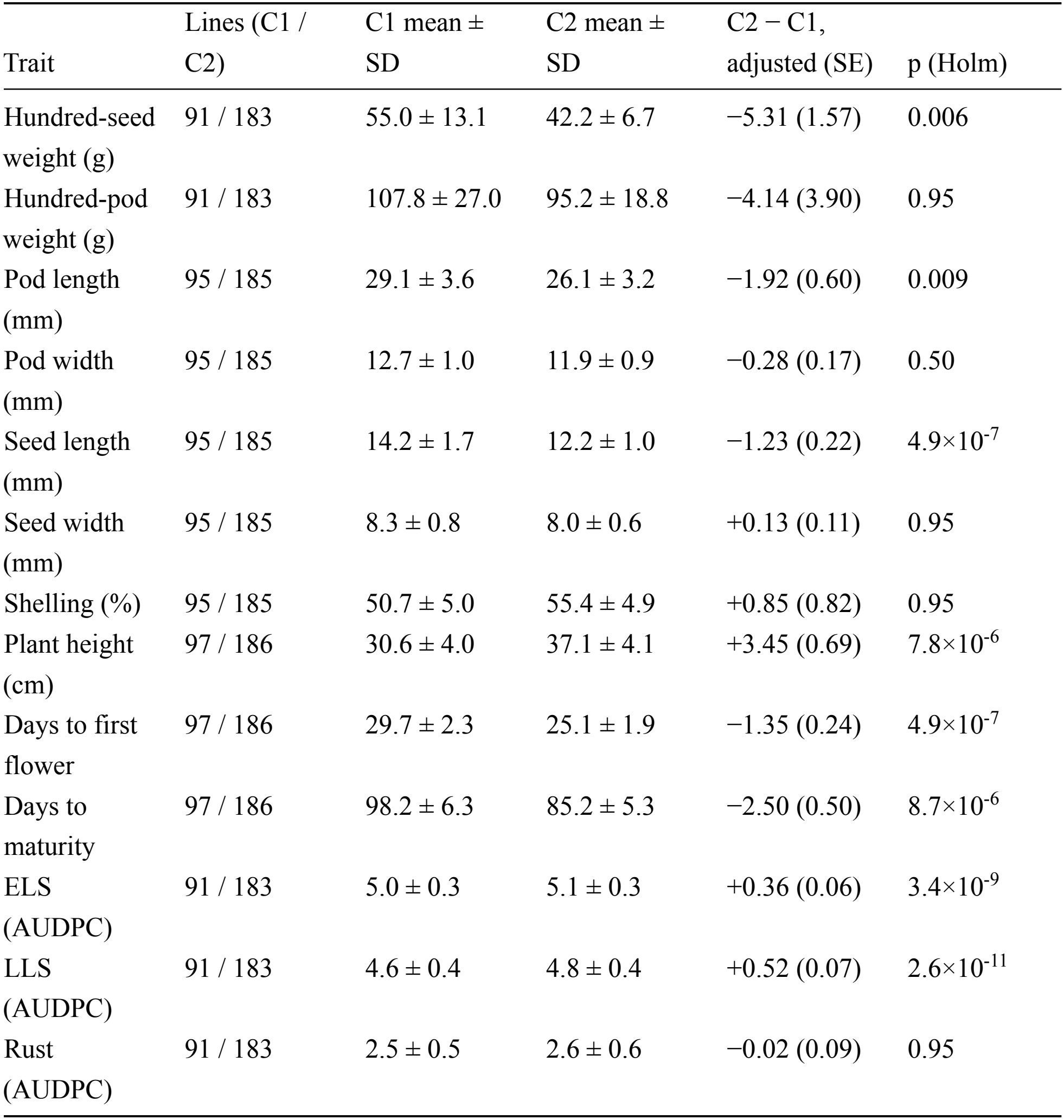
Phenotype means of the lines used for prediction and association, by subspecies. Values are line BLUEs, two-season for the eight traits scored in both seasons, season 2 for seed and pod weight, and the two-season mean of the AUDPC BLUEs for disease. C1, hypogaea. C2, fastigiata. AUDPC, area under the disease progress curve. Means by trial and season are in Supplementary Table S17.

Disease pressure differed sharply between seasons. Late leaf spot at harvest averaged 2.0–2.1 in S1 and 6.2–6.7 in S2. Rust at harvest exceeded the minimum score on 59–69% of S1 plots but on only 4–7% of S2 plots. The rust phenotype comes mainly from S1.

Within single trials, entry-mean heritability was high. Medians were 0.83 (S1 SC), 0.82 (S1 LC), 0.80 (S2 SC) and 0.90 (S2 LC) (Fig. 6b; Supplementary Table S7). Hundred-seed weight and hundred-pod weight (0.98 in both trials) and days to maturity (0.94–0.98) were the most heritable traits.

**Figure 6.**
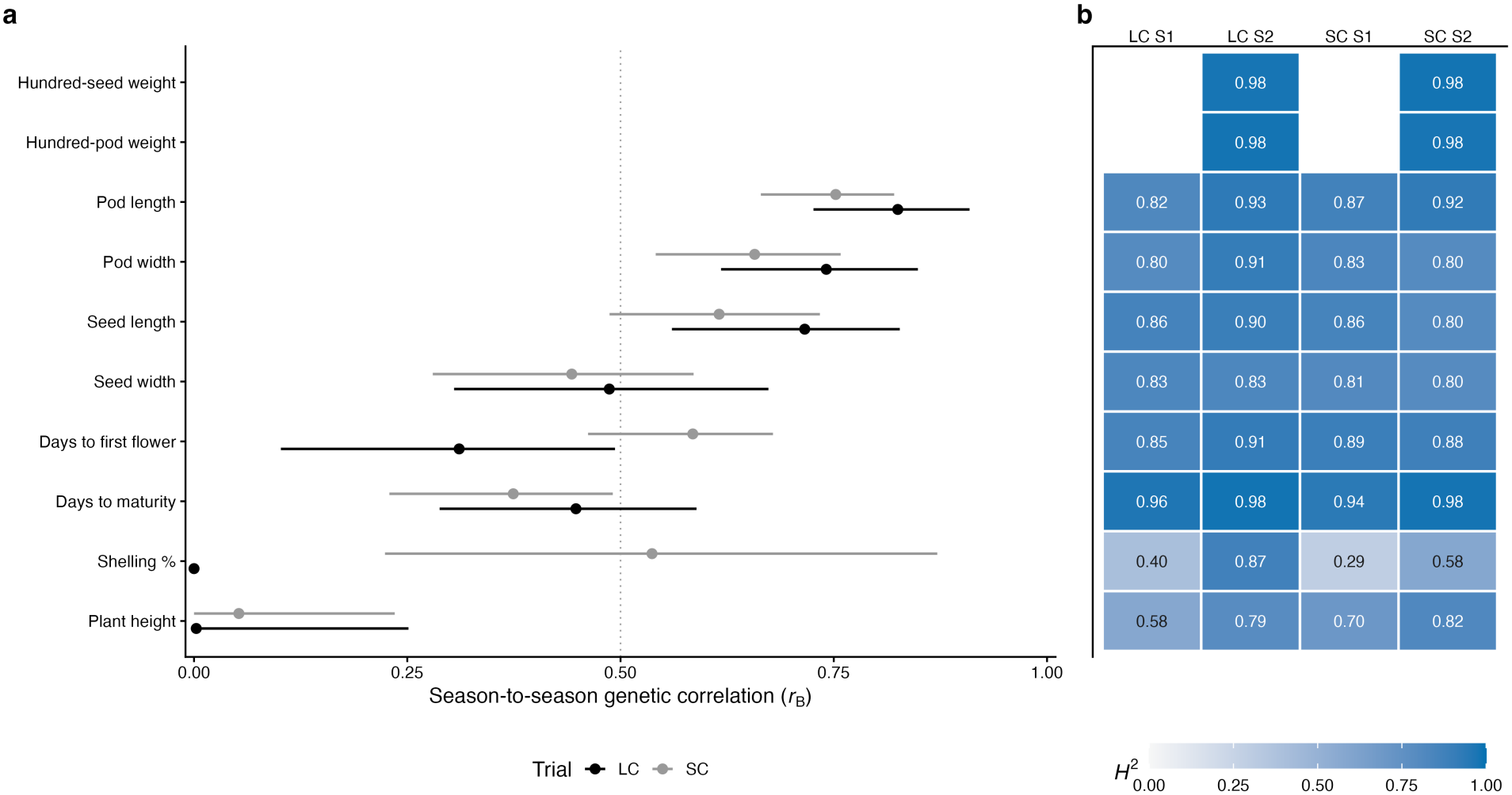
Heritability within trials and stability across seasons. (a) Type-B genetic correlation between seasons (*r_B_*) for the eight traits scored in both seasons, in the long-cycle (LC) and short-cycle (SC) trials. Points are the REML estimates and bars 95% parametric-bootstrap intervals (500 simulations). Shelling percentage in LC and plant height in LC have estimates at the lower bound of 0. (b) Entry-mean heritability (*H*^2^, Cullis et al. 2006) within each trial and season, as a heat map. Columns are the LC and SC trials in season 1 (S1) and season 2 (S2). Each cell gives the estimate and is shaded by its value. Seed and pod weight were scored in S2 only, leaving their S1 cells empty.

Genotype × season variance was significant for all eight traits scored in both seasons, in both cycles (p from 0.003 to 10^-156^, and all 16 tests stayed significant after Holm adjustment; Supplementary Table S8). The season-to-season genetic correlation *r_B_* was near zero for plant height (0.00 in LC, 0.05 in SC; Fig. 6a) and inconsistent between cycles for shelling percentage (0.00 in LC, 0.54 in SC). It was intermediate for days to first flower (0.31 in LC, 0.58 in SC), days to maturity (0.45, 0.37) and seed width (0.49, 0.44). It was highest for seed length (0.72, 0.62), pod width (0.74, 0.66) and pod length (0.83, 0.75). Rankings in one season therefore did not predict rankings in the next for plant height, predicted them poorly to moderately for flowering, maturity, seed width and shelling percentage, and predicted them moderately well for pod length, pod width and seed length. The pattern did not depend on the variance model, and season 1 had the larger residual variance for most pod and seed dimensions (Supplementary Note 5).

### 3.5 No locus reaches genome-wide significance in the single-locus scan

BIC chose no genotype principal components (k= 0) for every trait, and the EMMAX scans without a subspecies term showed mild deflation or none (λ_GC_ 0.81–0.98). No marker passed its genome-wide threshold under both nulls in any of the three models, with or without subspecies (Table 4; Supplementary Figure S4; Supplementary Table S9). Three top markers were suggestive. The hundred-seed weight marker AX-177639781 (A08, 48.34 Mb) was suggestive in all three models, with genome-wide p 0.053–0.055 with continuous ancestry, 0.067–0.068 without a subspecies term and 0.094–0.096 with the cluster label. The hundred-pod weight marker AX-176807312 (B07, 112.90 Mb) was also suggestive in all three models, with genome-wide p 0.089–0.090 without a subspecies term, 0.061 with the cluster label and 0.098–0.099 with continuous ancestry. The late leaf spot (LLS) marker AX-176817586 (A06, 73.82 Mb) was suggestive with continuous ancestry only (genome-wide p 0.068–0.070). The other two models had different LLS top markers (B07 at 0.15 Mb and A04 at 119.35 Mb), with genome-wide p 0.43–0.49.

**Table 4.**
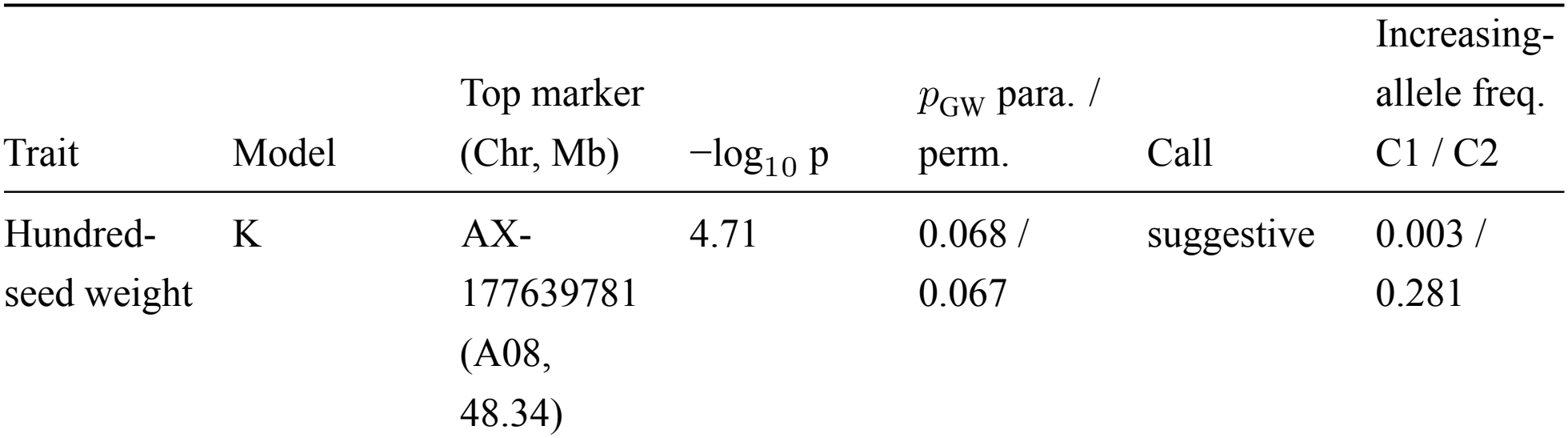
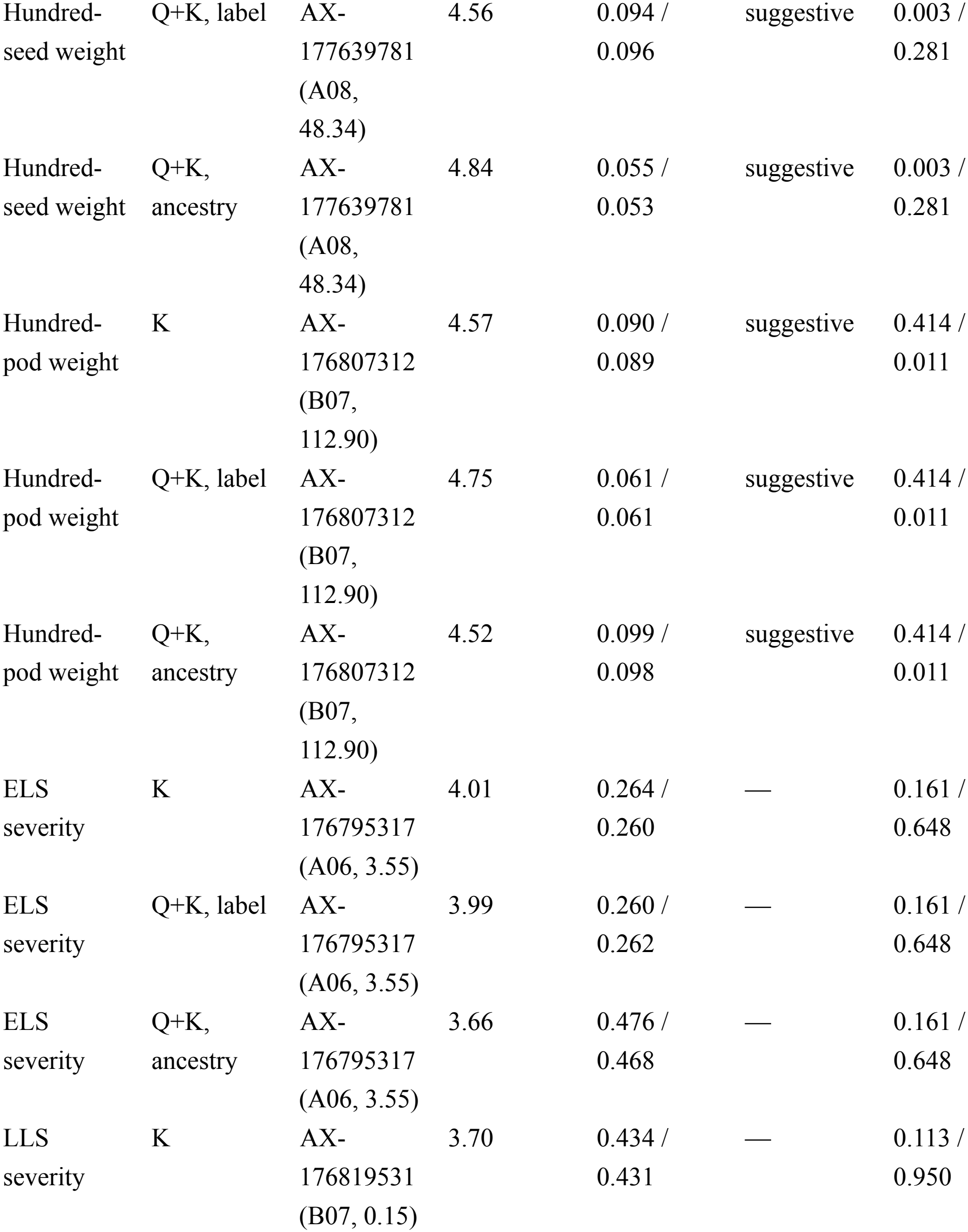
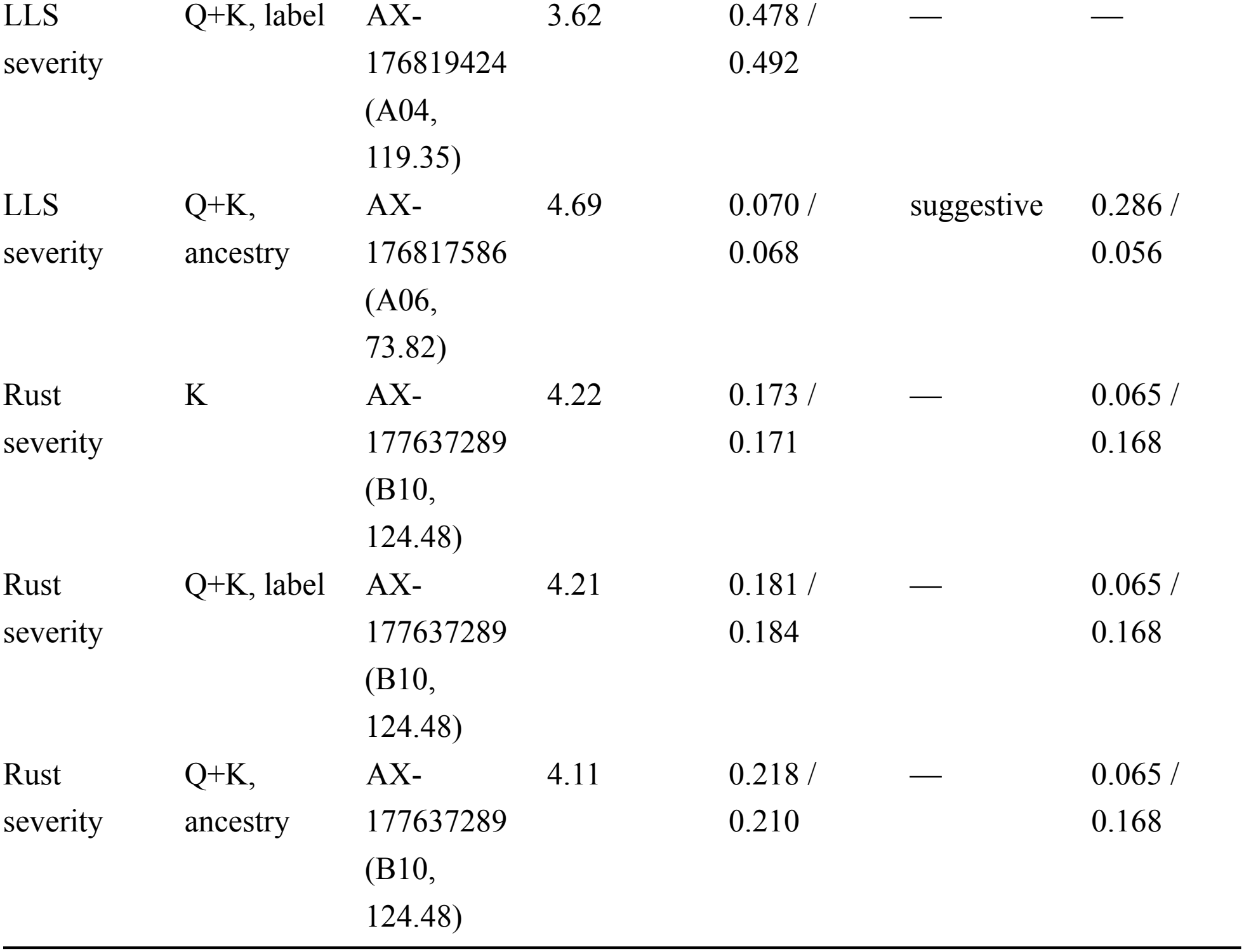
Top EMMAX marker per trait in the pooled scan (n = 274), without a subspecies term (K) and with subspecies as a fixed effect coded as the cluster label (Q+K, label) or as continuous ancestry (Q+K, ancestry). pGW = genome-wide p of the top marker under a parametric bootstrap (para.) and a whitened-residual permutation (perm.), 10,000 draws each. Significant = p_GW_ < 0.05 under both nulls in both Q+K codings. Suggestive = pGW <0.10 under both nulls, called separately for each coding. A dash marks a marker with neither call and, in the last column, one not carried into the locus analysis.

For ELS and rust, the top marker was the same in all three models, with genome-wide p of 0.26–0.48 (ELS) and 0.17–0.22 (rust). Two of the three suggestive markers belong to seed and pod weight, whose phenotypes are correlated (0.73–0.82 within subspecies). With five independent traits, three or more suggestive results would arise by chance about 1% of the time. The correlation between seed and pod weight, and counting a trait as suggestive in any of three models, make the real figure higher. Corrected for the five traits (Bonferroni), the genome-wide p-values of the seed- and pod-weight markers are 0.27–0.49 in the models where each is suggestive, and that of the LLS marker is 0.35. Within the subspecies in which each varies, B07 had an effect of 0.51 SD per allele in *hypogaea* (SE 0.10), and A08 an effect of 0.42 SD in *fastigiata* (SE 0.10).

No locus was therefore detected at the genome-wide level by the single-locus test, and those scans had low power. Under the GLS test, a marker needed to explain a median 16–20% of phenotypic variance (10th–90th percentile 11–31%) to be detected with 80% power, against 9% from the ordinary least-squares formula that ignores kinship and covariates. The multi-locus methods BLINK and FarmCPU, which select pseudo-QTNs and report each p-value conditional on them, ranked other markers first (Supplementary Note 6). Those p-values are extreme. Of the 30 top-three markers across five traits and two methods, 23 exceed a Bonferroni threshold of – log_10_*p* 5.19 for the 7,678 markers these scans tested (Fig. 7), reaching 12.02 (A05, seed weight, BLINK), 12.88 (B05, pod weight, BLINK) and 15.90 (A04, rust, BLINK). Two of the three suggestive markers of the single-locus scan are among the 23. The A08 marker appears at 6.76 (BLINK) and the B07 marker at 7.33 (FarmCPU), both under hundred-pod weight. The A08 marker is recovered under a different trait from the one for which it was suggestive. Neither multi-locus method ranked the suggestive A06 LLS marker in its top three (Supplementary Note 6). These 30 markers are not unusually differentiated between the subspecies. Their median allele-frequency difference between C1 and C2 is 0.641 against a panel-wide median of 0.571 over all 8,429 markers, and the difference is not associated with significance (Spearman *ρ* = –0.17, p = 0.38). The two criteria therefore disagree on calibration, on the model fitted and in part on which markers are involved (Supplementary Table S19). The A05 marker lies 0.32 Mb from a marker of the published seed- and pod-weight locus qPW_A05-2, within the 93.3–102.0 Mb A05 seed-size region on the same assembly (Gangurde et al. 2020). The 23 markers lie in gene-rich sequence rather than in gene deserts. Eight lie inside a gene and the median distance to the nearest gene is 2.6 kb, with a maximum of 36.0 kb (Fig. 7b; Supplementary Table S21). Eighteen have a seed-size or disease-resistance family within 500 kb. The only two SWEET sugar-transporter neighbours in the set fall at pod-weight markers, on B05 and on A08, and the three disease traits implicate receptor-like kinases, a chitinase, WRKY factors and, 31 kb from the rust marker on B10, an LRR and NB-ARC disease-resistance protein.

**Figure 7.**
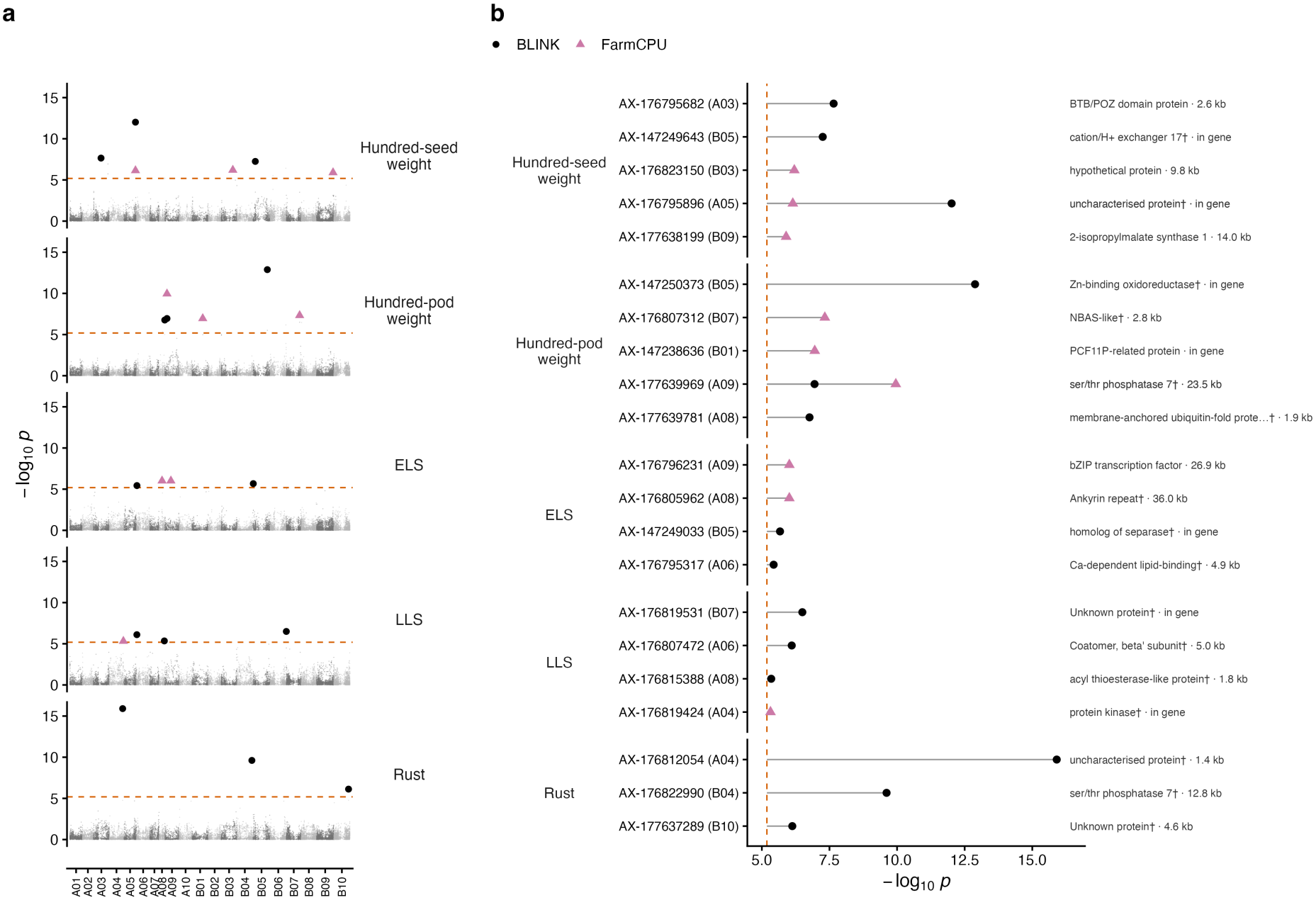
Markers ranked first by the multi-locus models. (a) — log_10_*p* along the genome for BLINK (black circles) and FarmCPU (purple triangles) in the pooled scan (n = 274), for the five traits of the inference family. Grey points are all 7,678 markers these scans tested, shaded alternately by chromosome. Coloured points are the three top markers of each trait-by-method scan that lie above the dashed line, which is the Bonferroni threshold for 7,678 markers (— log_10_ *p* 5.19). (b) The 23 of those 30 results that exceed the threshold, grouped by trait and ordered within trait by — log_10_ *p*. A marker that both methods rank for the same trait occupies one row and carries both symbols, and the 23 results occupy 21 rows. Beside it is the gene nearest the marker, its functional note from the PeanutBase annotation, and the distance to it, with 201cin gene201d where the marker lies inside the gene. Note: A dagger marks a marker with a seed-size or disease-resistance gene family within 500 kb, about one within-subspecies LD half-decay. Those genes are position neighbours and not demonstrated causes. These p-values are conditional on the pseudo-QTNs each model selected. They are not genome-wide test statistics and the threshold is a reference rather than the significance criterion of this study (see Methods). Marker identities, positions and allele-frequency differences are in Supplementary Table S19, and the full gene context is in Supplementary Table S21. ELS, early leaf spot; LLS, late leaf spot.

At the suggestive seed- and pod-weight markers (Table 4), the trait-raising allele was common in one subspecies and rare in the other. The A08 allele that raises seed weight had a frequency of 0.281 in *fastigiata* and 0.003 in *hypogaea*. The B07 pod-weight allele showed the reverse, with a frequency of 0.414 in *hypogaea* and 0.011 in *fastigiata*. The disease markers with continuous ancestry varied in both subspecies. At the suggestive LLS marker (A06, 73.82 Mb), the allele that raises severity had a frequency of 0.286 in *hypogaea* and 0.056 in *fastigiata*. No difference in effect between subspecies was detected at this marker or at the ELS (A06, 3.55 Mb) and rust (B10, 124.48 Mb) markers (heterogeneity p = 0.72, 0.72 and 0.70), but these tests had little power.

Consistent with these allele frequencies (Fig. 8a), A08 was detected only in the *fastigiata*-rich SC trial (-log_10_ p 3.84 vs 0.76 in LC) and B07 only in the *hypogaea*-rich LC trial (4.29 vs 0.97). Effect direction agreed between trials at both loci. In the robustness checks, run on the model without subspecies (Fig. 8b), LOCO kinship weakened neither marker (-log_10_ p 4.73–4.81). Each marker stayed at -log_10_ p ≥ 3 in 86–92% of 80% subsamples, although the top genome-wide marker fell within ±1 Mb of it in only 41–44% of subsamples. Under the inverse-normal transform, -log_10_ p was 4.40 (A08) and 3.54 (B07), and on the raw BLUE scale it was 3.22 and 5.72. Thresholds were not recomputed for these scales, which serve as robustness checks only. The LLS marker on A06 was weaker on every check, with –log_10_ p 3.53 in the model without subspecies, 3.74 with LOCO kinship, 2.91 in SC and 1.28 in LC, and ≥ 3 in 46% of subsamples.

**Figure 8.**
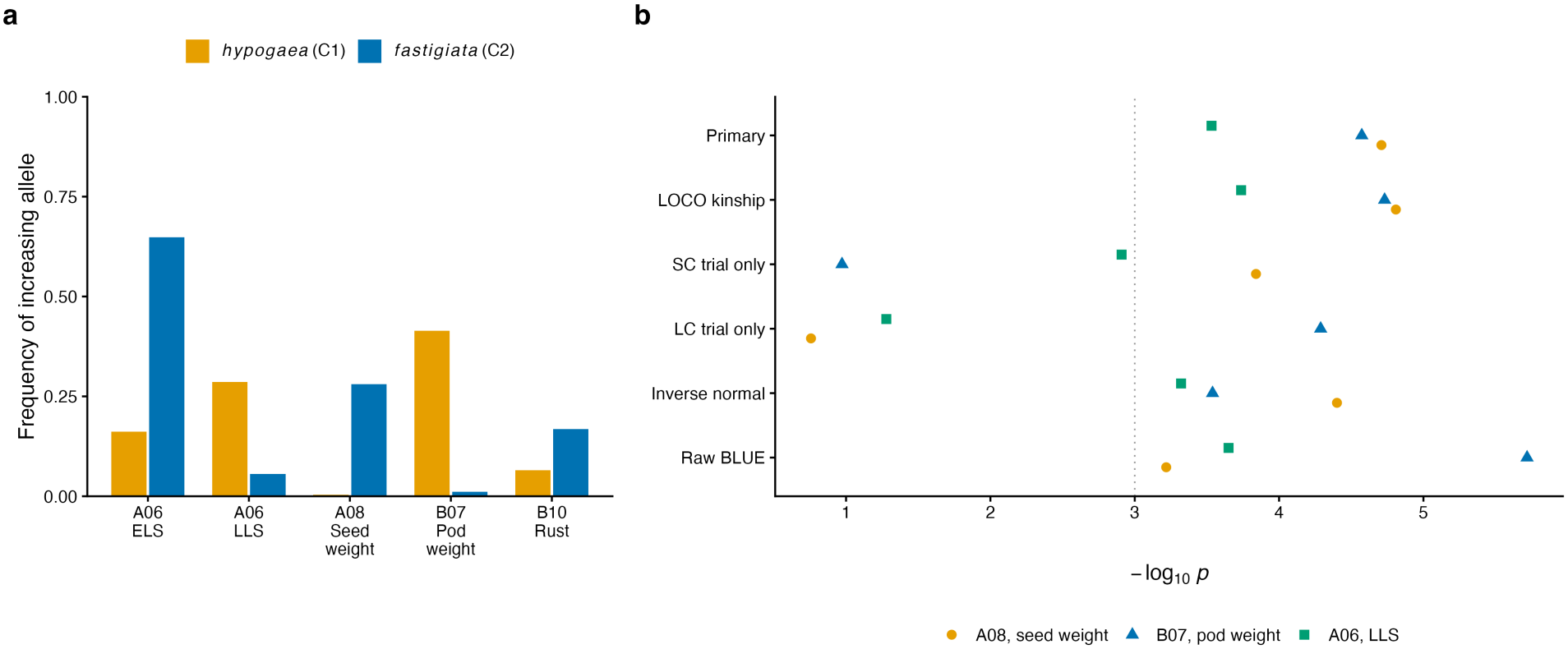
Allele frequency and robustness at the top association markers, with subspecies ancestry in the model. (a) Frequency of the trait-increasing allele at the top marker for each of the five traits scanned, in *hypogaea* (C1) and *fastigiata* (C2), over all 1,049 accessions. In this model the seed-weight (A08), pod-weight (B07) and LLS (A06) markers are suggestive (Table 4). (b) Robustness of the three suggestive markers across the checks described in the Methods: the primary scan, leave-one-chromosome-out kinship, each trial alone, and the inverse-normal and raw BLUE phenotype scales. The dotted line marks — log_10_*p* = 3. Full values, subsampling rates and effect estimates are in Supplementary Table S10. Manhattan plots for the same scans are in Supplementary Figure S4.

### 3.6 Genomic selection matches phenotypic selection only at two to three genomic cycles per field cycle

Within subspecies, predictive ability for hundred-seed weight was 0.36 (C1, 71 training lines) and 0.32 (C2, 143 lines). For hundred-pod weight it was 0.32 (C1) and 0.49 (C2). The learning curves were nearly flat over the observed range (Supplementary Figure S5), which makes projections to larger training sets depend on the fitted ceiling. For *fastigiata* at 500 lines, the fixed- and free-heritability fits gave 0.52 and 0.37 for seed weight, and 0.65 and 0.51 for pod weight. No projection is made for *hypogaea* (see Methods), where the free fit did not converge from the starting value for seed weight and reached an implausible *M_e_* ≈ 2 for pod weight. The free *fastigiata* fits settled on implausibly few effective chromosome segments *(M_e_* ≈ 6–11), and the fixed fit lies above the observed accuracies at the largest training sizes. The two fits span a sensitivity range rather than bracketing the true value.

Seed and pod weight were highly heritable within a trial (H^2^ = 0.98), and the accuracy of phenotypic selection on entry means was close to its maximum (*r*_PS_ ≈ 0.99). For genomic selection to match it in gain per year at current training sizes (Fig. 9a), the breeding cycle must be shortened by a factor of 2.7 (*hypogaea*) to 3.1 (*fastigiata*) for seed weight and 2.0 to 3.1 for pod weight (Supplementary Table S12). At 500 training lines in *fastigiata*, the factor would fall to 1.9–2.7 for seed weight and 1.5–1.9 for pod weight, across the two fits. These are point values, with no valid interval.

**Figure 9.**
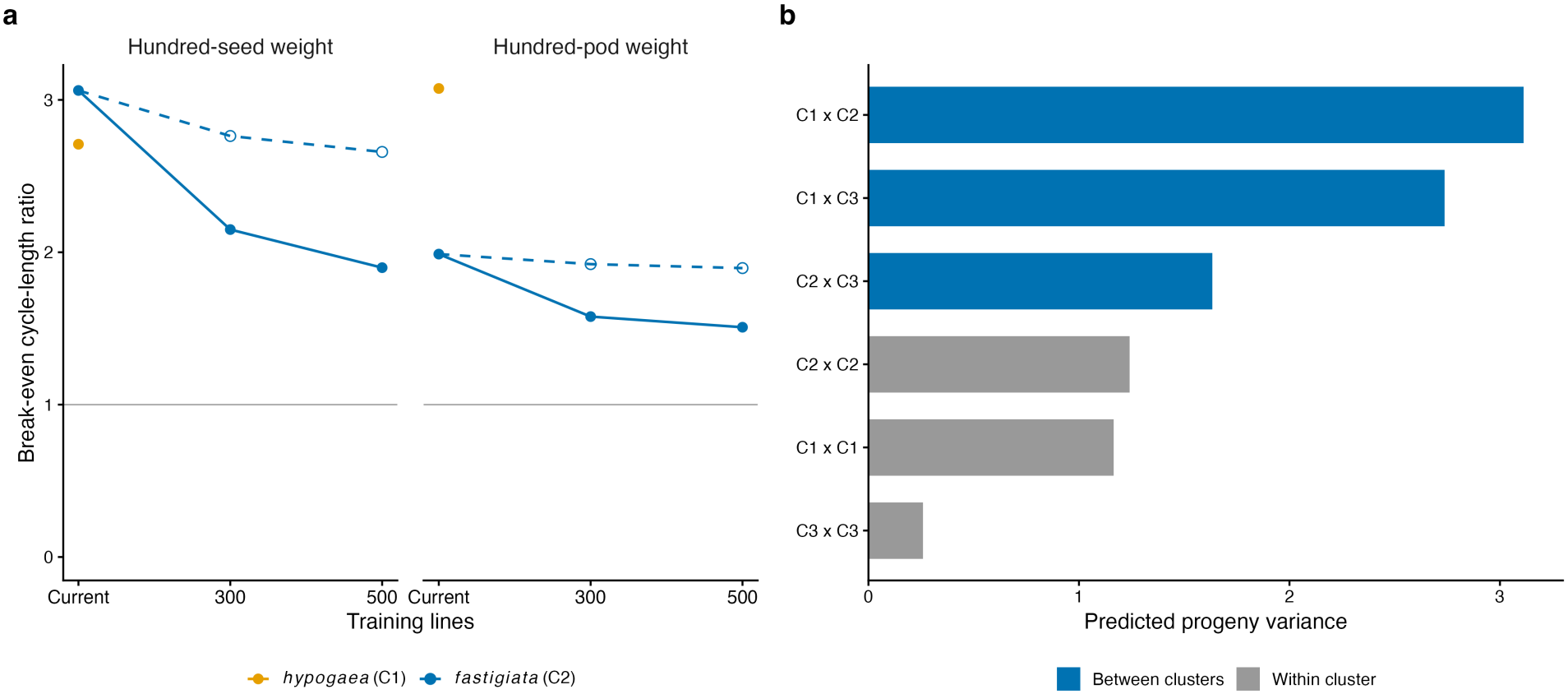
Decisions the results bear on. (a) Break-even cycle-length ratio, the factor by which the genomic-selection cycle must be shorter than the field-selection cycle to give equal gain per year, at current training size (observed predictive ability at the largest training set) and projected to 300 and 500 lines (*fastigiata* only). Current values are observed. Projected filled points on solid lines use the fixed-heritability fit, and open points on dashed lines the free fit. Both projections depend on fits whose limits are set out in the Methods and Supplementary Figure S5. The grey line marks equal cycle length. (b) Mean predicted progeny variance of candidate crosses, by the clusters the two parents come from, from 30 parents sampled per cluster. Larger values mean a cross is expected to segregate more widely (see Supplementary Table S20 and Supplementary Figure S6.)

In a forward simulation of a *fastigiata* programme (Supplementary Note 1), a genomic model trained once and never updated lost most of its accuracy within a few cycles of selection. Even when all 633 *fastigiata* lines formed the training set (the 645 of C2 less the Precol and 12CS lines), accuracy fell from 0.24–0.31 after one cycle to 0.01–0.06 by cycle 5 across the two scenarios. Other outputs of the simulation depend on assumptions that the data cannot constrain and are not reported.

### 3.7 Data from an earlier season add more than model terms

A genomic reaction-norm model with a genotype × season kernel changed predictive ability by at most 0.011 in either direction, whereas one season of a line’s own data raised it from 0.300 (CV1) to 0.432 (CV2), a gain of about 0.13 (Table 5; Supplementary Note 7).

**Table 5.** Predictive ability with and without season information. Reaction norm, main-effect GBLUP (baseline) against a model that adds a genotype × season kernel (season-informed), averaged over the eight traits scored in both seasons, for new lines (CV1) and for known lines in a new season (CV2). Multi-trait, single-trait GBLUP (baseline) against a four-trait model that kept the test lines’ season-1 seed length, seed width and plant seed weight (season-informed), and a regression on those season-1 traits without markers, for season-2 seed and pod weight (269 lines, five folds × three repeats). Predictive ability is the correlation between prediction and observed phenotype. Per-trait values are in Supplementary Tables S13 and S14. LC, long-cycle trial. SC, short-cycle trial.

| Comparison | Target | Trial | Baseline | Season-informed | Difference | Season-1 traits only |
|---|---|---|---|---|---|---|
| Reaction norm | CV1 | LC | 0.273 | 0.271 | −0.002 | – |
| Reaction norm | CV1 | SC | 0.327 | 0.338 | +0.011 | – |
| Reaction norm | CV1 | Both | 0.300 | 0.304 | +0.005 | – |
| Reaction norm | CV2 | LC | 0.386 | 0.385 | −0.001 | – |
| Reaction norm | CV2 | SC | 0.478 | 0.473 | −0.005 | – |
| Reaction norm | CV2 | Both | 0.432 | 0.429 | −0.003 | – |
| Multi-trait | Hundred-seed weight | S2 | 0.385 | 0.476 | +0.091 | 0.503 |
| Multi-trait | Hundred-pod weight | S2 | 0.439 | 0.505 | +0.065 | 0.449 |

Season-1 seed measurements also improved prediction. When season-2 seed and pod weight were masked, a multi-trait model that kept the lines’ season-1 seed length, seed width and plant seed weight raised predictive ability from 0.38 to 0.48 for seed weight and from 0.44 to 0.50 for pod weight, compared with single-trait GBLUP. A regression on the season-1 traits alone, with no markers, was slightly more accurate for seed weight (0.50) but less accurate for pod weight (0.45; Table 5).

### 3.8 Crosses between the clusters are predicted to segregate more widely

Pairwise identity-by-state distance was about twice as large between clusters as within them. The median was 0.256 within C1 and 0.238 within C2, against 0.566 between them. Within C3 it was 0.038 (Supplementary Table S20).

Predicted progeny variance followed the same ordering (Fig. 9b). Crosses between C1 and C2 had a mean Mendelian sampling variance of 3.11, against 1.16 within C1 and 1.24 within C2, 2.5 to 2.7 times as large. Crosses within C3 had a mean of 0.26. All 111 accessions assigned to C3 are Precol lines.

## 4. Discussion

### 4.1 Each subspecies is its own training population

Accuracy fell when a model crossed from *hypogaea* to *fastigiata*, or back, in almost every comparison, and the direction was the same under sparse, non-additive and admixture-free models and within a single trial. At this sample size no single test is decisive, and the evidence depends on the consistency of direction across traits and designs. Similar losses have been reported between cattle breeds and between barley subpopulations, where adding distant individuals to a training set can lower accuracy instead of raising it (Lorenz and Smith 2015; Wientjes et al. 2015). Accuracy also declines with the genetic distance between training and target sets (Scutari et al. 2016). Our results place the two groundnut subspecies in that regime, despite their shared domestication history (Krapovickas and Gregory 2007; Bertioli et al. 2019). In GINA, however, adding the other subspecies to a full within-subspecies training set made no detectable difference on average, although the intervals leave room for moderate effects in either direction. Seed weight gained slightly in both subspecies, but neither gain survived correction. Whether pooling improves prediction of seed weight requires a larger test.

### 4.2 Across traits, genotype structure explains only part of the loss

Even with identical gene action, structure removes 29–31% of accuracy between subspecies. The two subspecies account for most of the marker variance in this collection, ten times as much as the programmes nested within them. A model trained in the other subspecies therefore moves further in marker space than one crossing between breeding programmes. Linkage phase diverges at the spacing of the Axiom_Arachis2 array, and the two suggestive seed- and pod-weight loci vary in only one subspecies. Both mechanisms are standard explanations for poor transfer between populations (de Roos et al. 2008; Wientjes et al. 2015). The observed loss was larger, and three explanations are consistent with it. Gene effects, or what a trait measures, may differ between the subspecies, which would fit the distinct seed and pod morphology of the market types (Krapovickas and Gregory 2007). The cross-subspecies model was also trained largely on lines from the other trial. Genotype × trial interaction could therefore add to the loss. The within-trial design could not settle this. Its long-cycle arm returned negative cross-subspecies values for most traits, which a fixed 20-line training set can produce on its own. We interpret that arm as a design artefact rather than a biological effect. Finally, causal variants private to one subspecies, the pattern seen at both suggestive markers here, would lower transfer below what the simulation assumes. Separating these explanations requires lines of both subspecies tested side by side in common trials, which would also allow a direct estimate of the between-subspecies genetic correlation. Seed and pod weight, taken alone, offered too few tests to say how much of their loss is structural.

### 4.3 Re-ranking between seasons depends on the trait

Genotype × season variance dominated plant height and long-cycle shelling percentage and was large for flowering and maturity, whereas pod length, pod width and seed length ranked fairly consistently. The two seasons were the major and minor rainy seasons of one year, and the interaction measured here combines season type with that year’s weather. The minor season was unusually wet and humid, and its heavy late leaf spot may have shortened maturity and limited pod filling, which would add to the re-ranking of maturity and shelling percentage. The reaction-norm kernel did not improve prediction. In groundnut multi-environment trials, by contrast, adding a genotype × environment term improved accuracy (Pandey et al. 2020; Lubanga et al. 2025). Those trials spanned many environments. Two seasons allow the interaction to be measured but not described, and predicting performance in new environments needs environmental covariates (Malosetti et al. 2016). The plant-height result carries the weakest measurement support of the eight traits, since the two seasons differ in both sampling protocol and trial mean. Its near-zero *r_B_* should not be read as a pure genetic result. For traits that re-rank, a line’s own data from one season improved prediction more than any model term tested here, and season-1 traits predicted season-2 seed weight better than markers alone, as expected when a correlated secondary trait is recorded on the selection candidates themselves (Jia and Jannink 2012).

### 4.4 The suggestive seed- and pod-weight loci show one way markers fail between subspecies

Neither the seed-weight nor the pod-weight marker reached genome-wide significance. This result is expected. Only loci of very large effect were within reach, and groundnut seed size is polygenic (Luo et al. 2018; Gangurde et al. 2020). The two loci are informative through their allele distribution. At both loci, the trait-raising allele was common in one subspecies and rare in the other. A model trained in *hypogaea* cannot learn the A08 seed-weight locus, which barely varies there. The same mechanism is invoked for poor transfer between cattle breeds (Wientjes et al. 2015). The A08 marker lies close to two SWEET sugar transporters. SWEET genes load sugar into the developing seed (Chen et al. 2015). No same-trait locus mapped on the same assembly lies at the A08 marker, although seed-weight quantitative trait loci on A08 have been placed by linkage mapping alone (Gangurde et al. 2020). The main seed-size loci are on A05 and A07 (Luo et al. 2018; Chu et al. 2020; Gangurde et al. 2020), and BLINK’s top seed-weight marker lay 0.32 Mb from a marker of the A05 locus, which does not constitute evidence of association. The foliar-disease scans gave one weak lead, an LLS marker on A06 that was suggestive in one of three models and weaker on every robustness check. The same African collection has been scanned for leaf spot before. Oteng-Frimpong et al. (2023) screened 294 of these lines on the same array in Ghana over two years and reported associations on 16 chromosomes under multi-locus models, and Achola et al. (2023) mapped rosette resistance in the same core mainly to chromosome A04, with further associations on B04. Our single-locus scan with a kinship genome-wide null recovered none of those regions at the genome-wide level, which is what a stricter threshold and a smaller panel would predict rather than a contradiction. Running the same multi-locus models on these data reproduces that pattern. BLINK and FarmCPU return 23 markers above a Bonferroni threshold, two of the three suggestive single-locus markers among them. Whether a scan of this panel reports loci therefore turns on the model and the threshold rather than on the data, and a multi-locus report in this crop should be read with that in mind. Mapping studies place resistance to early and late leaf spot at largely separate loci (Han et al. 2018; Chu et al. 2019). The strong genetic correlation between the two diseases in this panel (Supplementary Note 7) is not consistent with that finding, and its source is unresolved. All three markers need replication in an independent panel, since effect estimates at this sample size carry winner’s-curse inflation (Xu 2003).

### 4.5 The subspecies differ in the traits that matter most to the programmes

The two subspecies separate on exactly the traits the GINA programmes select, which is why the subspecies difference matters in practice. *Hypogaea* lines carried seeds 5.3 g heavier per hundred and matured 2.5 days later, the seed-size and duration contrast that defines the Virginia and Spanish market types (Krapovickas and Gregory 2007). A breeder who selects on seed size is therefore selecting partly on subspecies, and a pooled model inherits that structure. The foliar-disease difference runs the other way from what exposure alone would give. *Fastigiata* lines reached higher ELS and LLS AUDPC despite maturing earlier and therefore spending less time in the field, which makes disease escape an unlikely explanation. Leaf spot resistance in cultivated groundnut traces in large part to *A. cardenasii* introgressions that international seed exchange carried into African cultivars (Bertioli et al. 2021). Whether those segments are over-represented in the *hypogaea* accessions of this collection is one explanation to test directly. Disease and trial are confounded here as subspecies and trial are. The difference needs lines of both subspecies in one trial before it can be attributed to subspecies.

### 4.6 Genomic selection for seed and pod weight needs a much shorter cycle to outperform field selection

Seed and pod weight are highly heritable within a trial, which puts field selection on entry means close to its maximum accuracy, and genomic selection can increase gain per year only by shortening the breeding cycle. The required shortening means about three genomic-selection cycles for every field cycle for seed weight, and two to three for pod weight, which needs off-season nurseries or rapid generation advance (Watson et al. 2018). This agrees with the finding that the advantage of genomic selection comes mainly from a shorter breeding cycle (Heffner et al. 2010). The comparator here is field selection on replicated entry means in the target season, the strongest form of phenotypic selection. The calculation assumes that within-trial heritability holds across seasons, which remains untested for seed and pod weight, which were scored in one season. Two features of the seed-weight phenotype qualify the figure. It was scored in the minor season alone, which was unusually wet and carried heavy late leaf spot, and part of the genetic variance may reflect tolerance of that pressure rather than seed-filling capacity. The subspecies also differ in seed weight by 5.3 g per hundred, although the break-even calculation is made within subspecies and is not affected by that difference. An illustrative simulation (Supplementary Note 1) also suggests that a model trained once loses accuracy quickly as selection proceeds.

### 4.7 Limitations and future work

The two maturity-cycle trials differ in subspecies composition, which confounds subspecies with trial. The within-trial design addresses this, but only with very small training sets. Seed and pod weight were scored in one season, leaving their season-to-season stability untested. If they re-rank like the other traits, both *r*_PS_ and *r*_GS_ are overstated against a multi-season target, and the net effect on the break-even ratio is unknown. With about 280 phenotyped lines, the association study had 80% power only for loci explaining 16–20% of the phenotypic variance or more, and the single within-versus-cross tests are underpowered. Finally, the call set excludes markers that are rare in cultivated groundnut, which left wild introgressions in the Precol lines untraceable. A follow-up study would phenotype at least 300 lines per subspecies over three or more seasons of both types, with on-station weather and sowing dates recorded, and with lines of both subspecies in every trial. It would also genotype the Precol lines with probes diagnostic of wild alleles.

### 4.8 Implications for the GINA programmes

The divergence that limits prediction also partitions the collection’s crossable variance. Crosses between the two subspecies clusters are predicted to carry about two and a half times the progeny variance of crosses within either one, which is about 1.6 times the standard deviation. A programme that needs new variation has reason to cross between subspecies even though a model trained in one does not transfer to the other. Prediction should stay within a subspecies, crossing should move across it, and the progeny of such crosses would need training data of their own before prediction applied to them. This is the usefulness argument of Schnell (1982), later formalised for genomic selection as optimal cross selection on predicted within-family variance (Lehermeier et al. 2017; Allier et al. 2019).

The Precol lines are the opposite case. They are the most uniform group in the collection, with a median within-group distance of 0.038 against 0.238 and 0.256 within the two subspecies clusters, and crosses among them are predicted to segregate least. Although 111 accessions carry the label, they contribute far less distinct material than that count suggests. A programme drawing parents from the Senegalese collection gains little by sampling more of them, which is consistent with their origin as a set of related interspecific derivatives (Fonceka et al. 2012).

For the GINA network, a model trained only on the other subspecies should not be applied. Adding its lines to a within-subspecies training set made no detectable difference on average, and whether they help seed weight needs a larger test. For traits that re-rank between seasons, multi-season testing should come before more elaborate prediction models. The suggestive markers are leads to replicate in an independent panel, not selection markers. Genomic selection for seed and pod weight is worth adopting only where one field cycle allows two to three genomic cycles at current training sizes (2.7–3.1 for seed weight), and the model will need retraining as selection proceeds.

## 5. Data availability

Genotype data for the GINA collection are available through the Gigwa system on PeanutBase under the African_Lines_1049 project (https://www.peanutbase.org/gigwa/; Condé et al. 2023). Daily weather data were obtained from the NASA Langley Research Center POWER Project, funded through the NASA Earth Science Directorate Applied Science Program.

The cleaned phenotype tables, the filtered marker matrix analysed here, and every analysis script are available at https://github.com/K-nie/gina-groundnut-genomic-prediction, with the code under the MIT licence and the derived tables under CC BY 4.0. The same content is archived on Zenodo at https://doi.org/10.5281/zenodo.25344436. All data underlying the conclusions of this article are available from the sources listed above, within the article, or within its figures, tables and supplementary files.

## Acknowledgements

The GINA germplasm collection and the genotyping analysed here were supported by the United States Agency for International Development through Cooperative Agreement No. 7200AA18CA00003 to the University of Georgia as management entity for the Feed the Future Innovation Lab for Peanut (2018–2023). The contents are the responsibility of the authors and do not necessarily reflect the views of USAID or the United States Government.

## Author contributions

Benjamin Aboagye Danso and Benjamin Narh-Madey contributed equally to this work. Roles follow the CRediT taxonomy. BAD: conceptualization, methodology, investigation, resources, supervision, project administration, writing – original draft, writing – review and editing. BN-M: methodology, software, formal analysis, data curation, visualization, writing – original draft, writing – review and editing. PA: investigation, data curation, writing – review and editing. MO-W: investigation, data curation, writing – review and editing. TA-Y: investigation, data curation, writing – review and editing. WK: investigation, resources, writing – review and editing. CN: investigation, resources, writing – review and editing. RO-F: investigation, resources, writing – review and editing. All authors read and approved the submitted version.

